# Antibiotic resistance patterns and presence of blaTEM, blaCTX-M-15, tetA, and mecA resistance genes in bacterial isolates from urine of apparently healthy female university students in southwestern Uganda

**DOI:** 10.64898/2026.12.14.773782

**Authors:** Nakalema Fridaus, Grace Kagoro, Hilda Ikiriza, Jeninah Atwebembeire

**Author notes:** Corresponding author (NF). Department of Biomedical Laboratory Science, Islamic University in Uganda, Kibuli, Kampala, Uganda (Nakalema Fridaus). These authors contributed equally to this work (Grace Kagoro, Hilda Ikiriza, Jeninah Atwebembeire).

## Abstract

The female urinary tract can harbor transient or resident bacteria that influence urinary system health. These bacteria can silently acquire antimicrobial resistance genes and may act as reservoirs that contribute to the dissemination of resistant strains. However, little is known about resistance patterns and antimicrobial resistance gene presence in urine bacteria from apparently healthy young women in Uganda. This study assessed antibiotic resistance patterns and detected the presence of selected antimicrobial resistance genes in bacterial isolates from urine of apparently healthy female undergraduate students at Mbarara University of Science and Technology, Uganda. The study was a quantitative cross-sectional study, conducted among 325 participants. Clean-catch midstream urine samples were collected and then subjected to standard urine culture, conventional bacterial identification, and Kirby-Bauer disk diffusion antimicrobial susceptibility testing. We used conventional methods and real-time PCR to detect selected antimicrobial resistance genes: blaTEM, blaCTX-M-15, tetA, and mecA. Data were analysed using Microsoft Excel and R version 4.4.1. Of 325 specimens, 57 (17.5%) showed significant bacterial growth. The predominant isolates were *Escherichia coli* (17/57, 29.8%), *Staphylococcus aureus* (15/57, 26.3%), and *Klebsiella pneumoniae* (12/57, 21.1%). Antibiotic resistance was highest to folate inhibitors/cotrimoxazole (50.9%), penicillins (45.6%), and tetracyclines (36.8%); 24/57 (42.1%) isolates were multidrug-resistant. Culture positivity was associated with urination frequency, UTI episodes in the preceding 12 months, and non-prescribed antibiotic use (p < 0.05), these were unadjusted associations and should be explored further. Real-time PCR analysis of 18 selected isolates showed blaTEM was detected in 18/18, blaCTX-M-15 in 17/18, and tetA in 17/18; mecA was detected in 1/4 Staphylococcus isolates tested. These findings demonstrate the presence of antimicrobial resistance and selected resistance genes among urinary bacterial isolates in apparently healthy female undergraduate students and highlight the need for continued antimicrobial stewardship and surveillance in this population.

## 1. Introduction

Urinary tract infections (UTIs) are among the most common bacterial infections worldwide, and they disproportionately affect women [1]. Women become more susceptible because of anatomical and physiological factors, such as their shorter urethra and the proximity of their urethral opening to the perianal region, which facilitates ascending infection by enteric bacteria [2]. Among women of reproductive age, UTIs are associated with increasing morbidity rates, recurrent infections, impaired quality of life, and, if not adequately treated, result in severe urinary tract complications [3, 4]. The global burden of UTIs is increasing, associated with 404.6 million cases and accounting for approximately 236,786 deaths worldwide reported in 2019 [5], and the prevalences are reported higher in young women and female students than in males (14.6% and 7.4%, respectively). In sub-Saharan Africa, the overall prevalence of UTI is reported to be 32.12% [6], and in Uganda its reported at 24.92% prevalence. Within Uganda, western Uganda is the second most affected region, with a UTI prevalence of 33%, second only to Northern Uganda [7].

Earlier research reported that urine from healthy individuals is sterile; however, recent evidence has shown that the female urinary tract can actually harbor a microbiome, some of which are transient, protective, commensal, or potentially pathogenic microorganisms even in the absence of clinical symptoms [8, 9, 10]. In women of reproductive age, these bacterial communities can include *Lactobacillus* species alongside with varying proportions of *Corynebacterium, Staphylococcus, Enterococcus, Streptococcus,* and *Proteus* species, among others [8, 11]. These recent insights have broadened our understanding that the presence of bacteria in the female urinary tract of apparently healthy individuals does not necessarily indicate active UTI infections.

Antimicrobial resistance (AMR) is an accelerating global public health crisis. In 2019, AMR caused an estimated 1.27 million deaths and was associated with 4.95 million deaths worldwide, with the potential to reach 10 million annual deaths by 2050 [12, 13]. Antibiotic exposure creates selective pressure favoring resistant organisms and, in some circumstances, may influence horizontal gene transfer. The importance here is that these bacteria colonizing or present within the urinary microbiome may acquire and become silent reservoirs of antimicrobial resistance genes (ARGs). These ARGs can be exchanged between bacteria through horizontal gene transfer mechanisms, including conjugation, transformation, and transduction, and may be carried on mobile genetic elements such as plasmids, transposons, and integrons [14]. Many advanced studies have reported this influence of antibiotics on genetic transfer in, for example, *Staphylococcus aureus* and *Escherichia coli* [15, 16]. Therefore, apparently healthy individuals may carry bacteria that are resistant or harbor resistance determinants (ARGs) despite having no symptoms of urinary infection. Assessing resistance and ARG carriage in these bacteria can accelerate AMR surveillance in Ugandan settings, where the main focus has been on isolates obtained from symptomatic patients.

Of particular interest were genes encoding resistance to commonly used antimicrobial classes: β-lactams, tetracyclines, and methicillin (blaTEM, blaCTX-M-15, tetA, and mecA, respectively). Studies in Uganda have reported these important resistance determinants; reports show high prevalence of *bla*CTX-M among extended-spectrum β-lactamase-producing isolates, *tet* genes among tetracycline resistance, and *mecA* among *Staphylococcus aureus* isolates [17, 18]. With increasing antibiotic resistance, acquiring and silently harboring ARGs in bacteria in apparently healthy female individuals may reduce the effectiveness of commonly used antibiotics and complicate the management of bacterial infections later upon use in the future.

Among University populations, female students are an important population for investigating the urinary microbiome and antimicrobial resistance because of their health-seeking behaviours, such as previous antibiotic exposure, unprescribed antibiotic use, urinary habits, and hygiene practices, which may influence and increase bacterial carriage and antimicrobial resistance [19]. However, in Uganda, the most available AMR surveillance data have been reported from clinical isolates and healthcare-attending populations, leaving limited information on culturable urinary bacteria, their antimicrobial susceptibility patterns, and antimicrobial resistance genes among apparently healthy populations [20, 21]. Therefore, there’s a gap in our understanding of antimicrobial resistance and ARG carriage occurring outside conventional clinical surveillance settings, particularly among apparently healthy young women in university populations in low-income settings. This research therefore provides insights into the AMR patterns and ARG carriage outside clinical settings, complements hospital-based surveillance, and provides information on resistance harboured among apparently healthy female populations. Our study also integrated targeted molecular detection to identify specific resistance determinants among cultured isolates, without general characterization of all possible mechanisms of antimicrobial resistance.

Several approaches are available for characterizing urinary bacteria and antimicrobial resistance. Standard urine culture allows isolation and identification of viable, culturable bacteria, although fastidious or low-abundance organisms may be missed using this method compared with expanded quantitative urine culture and molecular approaches [8]. Conventional methods such as Kirby-Bauer disk diffusion are often used to assess phenotypic antimicrobial susceptibility, while molecular methods, including conventional PCR and quantitative real-time PCR (qPCR), enable targeted detection of specific antimicrobial resistance genes [22, 23]. Combining phenotypic susceptibility testing with targeted molecular detection can therefore provide backed-up insights on resistance patterns and the presence of selected resistance genes, even though targeted PCR approaches were limited to the genes investigated.

This study therefore determined the prevalence of culturable bacterial growth, assessed the antimicrobial resistance patterns of the recovered bacterial isolates, and investigated the presence of selected antimicrobial resistance genes (blaTEM, blaCTX-M-15, tetA, and mecA) in bacteria isolated from urine of apparently healthy female undergraduate students at Mbarara University of Science and Technology in southwestern Uganda.

## 2. Materials and methods

### 2.1 Study design and setting

The study followed a quantitative cross-sectional study design among apparently healthy female undergraduate students at Mbarara University of Science and Technology (MUST), located in Mbarara City, southwestern Uganda. At the time of the study, MUST had 6,226 registered students, including 2,195 female students, of whom 1,734 were undergraduates. These female undergraduate students were distributed across six faculties: Medicine (462), Interdisciplinary Studies (119), Computing and Informatics (237), Applied Science and Technology (199), Science (215), and Business and Management Sciences (502), according to administrative enrolment records supplied by the MUST Admissions and Registration Office for the 2024/2025 academic year.

Microbiology analyses were conducted at the Microbiology Laboratory, Mbarara Regional Referral Hospital, Uganda. Molecular analyses were conducted at the Molecular and Translational Genomics Laboratory, Mbarara Regional Referral Hospital, and at Inqaba Biotechnical Industries (Pty) Ltd, South Africa.

### 2.2 Study population and eligibility criteria

The study population comprised female undergraduate students aged ≥18 years enrolled at MUST, regardless of their geographical origin within Uganda or beyond, so participants represented diverse regional backgrounds. Eligibility criteria included healthy female undergraduate students who provided written informed consent and reported no current UTI or a history of symptomatic UTI within the preceding six months, based on self-report. Exclusion criteria were students reporting current symptomatic UTI or UTI in the last 6 months. One questionnaire was completed, and one urine specimen was collected from each enrolled participant.

### 2.3 Sampling and sample-size determination

Participants were selected using stratified random sampling. 1,734 eligible female undergraduate students were stratified according to faculty, and the required sample was allocated proportionally to the female undergraduate population of each faculty. Within each faculty stratum, participants were selected by simple random sampling using the ballot method until the required number was attained.

The sample size was determined using Cochran’s formula for estimating a population proportion [24]. Because no reliable prior prevalence estimate directly applicable to the study population was available, a conservative expected proportion (*p*) of 0.50 was used to maximize variability [24]. At a 95% confidence level (*Z* = 1.96) and 5% margin of error (*e* = 0.05), the initial sample size was calculated as:

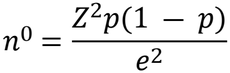

Where

n^0^: The minimum sample size for a large population.

Z: The z-value for the chosen confidence level (here, 1.96 for a 95% confidence level).

p: The estimated proportion of an attribute present in the population. 0.5 for maximum variability. (1 - p): The proportion of the population without that attribute.

e: The acceptable margin of error expressed as a decimal (0.05 for 5 %), giving an initial sample size of 384.16.

Because the target population was finite (*N* = 1,734), finite population correction was applied:

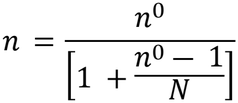

Where

n° is the initial infinite sample size (384), and N is the total finite population size (1734) giving a minimum required sample size of approximately 315 participants.

An additional 10 participants were included to cater for anticipated non-response, giving a final recruitment target size of 325 participants. The sample size was calculated for the overall study outcome rather than for a specific bacterial species because no bacterial species was pre-selected for isolation.

The final sample was proportionally allocated to the six faculties using:

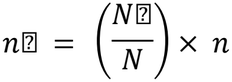

Where

n◻ = sample size allocated to stratum h (faculty)

N◻ = female undergraduate population of stratum h (faculty)

N = total female undergraduate population,

N= 1734 n = total sample size, n=325

This gave 87 participants from Medicine, 40 from Sciences, 37 from Applied Science and Technology, 23 from Interdisciplinary Studies, 44 from Computing and Informatics, and 94 from Business and Management Sciences.

Urine specimens from the recruited participants were cultured, and bacterial species isolated from significant bacterial growth were then identified and characterized.

### 2.4 Participant recruitment and completing questionnaire

After ethical approval and random selection within each faculty stratum, participants were recruited into the study from 12 February 2026 to 30 March 2026. Specimen collection took place during the same period, in female hostels and university residences. This was to provide an appropriate, comfortable, and private setting for full participant engagement and sample collection. We explained the study procedures to each potential participant and obtained written informed consent from all participants before enrolment and data collection. All participants were aged 18 years or older; therefore, parental or guardian consent was not required. Each participant was assigned a unique study identification code that linked the questionnaire, specimen container, and laboratory data without using participant names.

A structured questionnaire was administered before urine sample collection to obtain sociodemographic information, health, and behavioural factors relevant to study objectives, including age, faculty, previous UTI history, urinary and hygiene practices, previous antibiotic use, and non-prescription antibiotic use.

### 2.5 Urine specimen collection, preliminary screening and transportation

Each eligible participant provided one clean-catch midstream urine specimen in a sterile, leak-proof container labelled with the participant identification code, date, and time of collection. Participants were instructed to clean with water and dry the periurethral area with tissue, begin urinating without collecting the initial urine stream, and then collect the midstream urine portion directly into the sterile container without touching the inside of the container or the lid; the detailed procedure is shown in Fig.1. Containers were closed immediately after collection and returned to the research team.

**Fig. 1:**
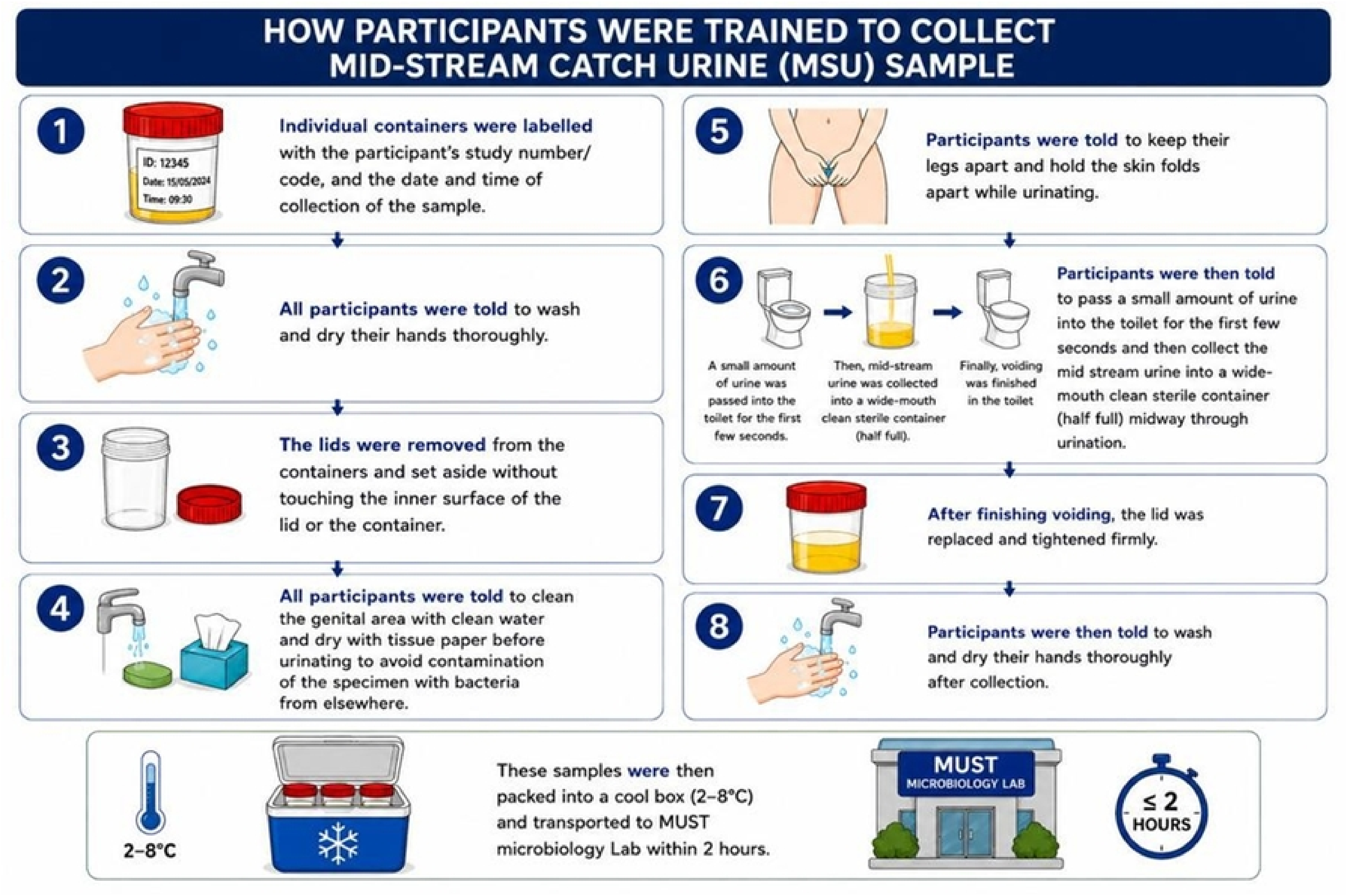
Instructions to participants on aseptic specimen collection

After collection, specimens were placed in insulated cooler boxes maintained at 2-8°C and transported to the laboratory within two hours. On arrival in the Lab, specimens were processed immediately or maintained at 2-8°C when processing and culturing were not possible immediately. Urine specimens underwent preliminary dipstick urinalysis, and the findings were recorded for complementary analysis. Dipstick testing was used as a preliminary urinalysis procedure and was not used to establish clinical diagnosis of UTI.

### 2.6 Prevalence of culturable bacteria in urine among apparently healthy females

#### 2.6.1 Standard Urine Culture

Urine specimens were cultured by inoculating 5 µL of urine onto cystine-lactose-electrolyte-deficient (CLED) agar and incubating aerobically at 37°C for 48 hours. Colonies were counted after incubation. For this study, growth of ≥50 colony-forming units (CFU) from the 5 µL inoculum, corresponding to ≥10⁴ CFU/mL, was used as the prespecified operational threshold for culture positivity and further microbiological analysis. Colony counts of 10⁴ - <10⁵ CFU/mL have been recognized as low-to-moderate-count bacterial growth in urine culture and may then be subjected to further microbiological evaluation depending on the clinical and laboratory context [25, 26]. Mixed growth, particularly three or more bacterial species in one urine specimen, was considered contamination and discarded; distinct colonies that met the study threshold were subcultured onto appropriate media, including MacConkey agar, blood agar, and mannitol salt agar, to obtain pure isolates and for identification.

#### 2.6.2 Biochemical tests

For Gram-negative bacteria, the organisms were differentiated into lactose fermenters and non-lactose fermenters. Lactose fermenters were subjected to different panels of biochemical tests including Triple Sugar Iron (TSI), Indole test, urea test, Sim’s motility test, and Simon’s citrate fermentation, while non-lactose fermenters were tested for glucose oxidation and enzyme oxidase production. For Gram-positive bacteria, Catalase production was detected, and catalase-positive colonies were tested for the coagulase test, incubation on mannitol salt agar, and DNase enzyme tests; catalase-negative strains were tested for bacitracin sensitivity.

### 2.7 The antimicrobial resistance patterns of bacteria in urine among apparently healthy females

Antimicrobial susceptibility testing was performed on pure bacterial isolates using the Kirby-Bauer disc diffusion method on Mueller-Hinton agar. Pure isolates were subcultured for 24 hours on nutrient agar to obtain discrete colonies. The discrete colonies were then emulsified in sterile peptone water; the suspension was vortexed, and its turbidity was adjusted to match a 0.5 McFarland standard. Using a sterile cotton-tipped swab, the suspension was evenly inoculated over the entire surface of Mueller-Hinton agar plates. Using sterile forceps, antibiotic discs were aseptically placed on the inoculated plates, and the plates were incubated aerobically at 37°C for 24 hours.

Twelve antimicrobial agents were tested: nitrofurantoin (300 µg), ampicillin (10 µg), ciprofloxacin (5 µg), ceftriaxone (30 µg), cefotaxime-clavulanic acid (20/10 µg), erythromycin (15 µg), chloramphenicol (30 µg), penicillin (1 unit), vancomycin (30 µg), tetracycline (30 µg), trimethoprim-sulfamethoxazole (1.25/23.75 µg) and cefotaxime (30 µg). Inhibition-zone diameters were measured in millimeters and interpreted as susceptible, intermediate, or resistant according to the Clinical and Laboratory Standards Institute (CLSI) M100, 35th Edition (2025) criteria. Multidrug resistance (MDR) was defined as acquired resistance to at least one antimicrobial agent in three or more antimicrobial categories. [27]. Intermediate susceptibility was not classified as resistance for MDR determination. *Escherichia coli* ATCC 25922 and *Staphylococcus aureus* ATCC 25923 were used as quality-control strains to verify the performance of the disk-diffusion procedure. Antibiotic results were interpreted according to applicable organism-specific CLSI criteria rather than applying the complete antimicrobial panel uniformly to all bacterial species.

The included antibiotics in the study were selected based on their relevance to current treatment guidelines and for tracking historical patterns of resistance among isolates, as shown in **Table 1**. Many empirical UTI treatment protocols and the Clinical and Laboratory Standards Institute (CLSI) [28] recommend nitrofurantoin for uncomplicated lower urinary tract infections because of its high urinary concentrations, good efficacy, and relatively low resistance rates [29]. Trimethoprim-sulfamethoxazole (TMP-SMX) and ciprofloxacin were included to assess resistance to historically common first-line agents and known resistance. Ciprofloxacin remains one of the most commonly prescribed antibiotics for urinary tract infections; its resistance rate is reported to be 6.8%, and resistance to TMP-SMX has reached 30%. [30] Cefotaxime-clavulanic acid, ceftriaxone, and ampicillin were included to represent broad-spectrum β-lactam options often used in more severe or complicated cases. Vancomycin was added as it is a fundamental antimicrobial agent for the treatment of severe infections caused by Gram-positive pathogens, particularly where *Enterococcus* or resistant *Staphylococcus* species may be involved. [31] Other agents, e.g., tetracycline, erythromycin, chloramphenicol, were included for a broader antimicrobial profile and to detect cross-resistance patterns. [32].

**Table 1:** The antibiotic panel selection rationale, according to their current role in UTI management in Uganda.

| **Category** | **Antibiotics in this study** | **Justification** |
|---|---|---|
| Currently used for UTI treatment | Nitrofurantoin (NIT), Ciprofloxacin (CIP), Ceftriaxone (CRO), Cefotaxime (CEFO) | Recommended or commonly used to treat uncomplicated and complicated UTIs in Uganda.<br>Nitrofurantoin remains a preferred first-line option, while ciprofloxacin is generally considered second-line. [33, 34, 35, 36, 37] |
| Limited empirical use due to widespread resistance | Ampicillin (AMP), Trimethoprim-Sulfamethoxazole (SXT), Tetracycline (TETRA), Chloramphenicol (CL) | Ugandan studies have reported substantial resistance to these agents among uropathogens, reducing their effectiveness for empirical treatment. [35, 36, 38] |
| Not routinely used for the treatment of UTIs | Penicillin (PEN), Erythromycin (ERY), Vancomycin (VAN) | These antibiotics target specific Gram-positive organisms and are not standard empirical therapy for community-acquired UTIs. [39] |
| ESBL detection agent | Cefotaxime-Clavulanic acid (CEFO-CLAV) | Used mainly for phenotypic confirmation of ESBL production rather than for routine treatment decisions. [40] |

### 2.8 Determination of the presence of *Bla-TEM, bla-CTX-M-15, Tet(A),* and *MecA* resistance genes in bacterial isolates in urine among healthy females

#### 2.8.1 DNA isolation from cultured cells

To ensure aseptic conditions and avoid contaminating DNA, all tips, tubes, and buffers were UV-irradiated. Following the protocol by Dashti [41], genomic DNA was extracted from bacterial colonies using a heat lysis method. Briefly, colonies were suspended in PCR-grade water and centrifuged, and the pellet was collected. 100 µL of PCR water was added to resuspend the pellet, then vortexed for one minute and then incubated at 95°C for 1 hour and 30 minutes using a heating thermal mixer. After incubation, the mixture was centrifuged at 15,000 rpm for 5 minutes to collect the supernatant containing genomic DNA; the supernatant was carefully transferred into sterile tubes and stored at ^-^20°C until molecular analysis.

#### 2.8.2 Selection of isolates for PCR gene amplification

Molecular testing was performed on purposively selected bacterial isolates instead of all 57 culture-positive isolates due to resource and reagent limitations. Selection was based on their phenotypic antimicrobial resistance profiles; although emphasis was placed on MDR isolates, some isolates with lower levels of phenotypic resistance were included to broaden the range of resistance investigated, that is to say, if an isolate did not show phenotypic resistance but harbored the selected resistance determinants. Therefore, 24 isolates were selected following antimicrobial susceptibility testing; 11 were tested with conventional PCR, and 18 were tested with real-time PCR; 5 isolates were tested by both conventional PCR and qPCR.

For conventional PCR done at the Molecular and Genomics Lab of Mbarara Regional Referral Hospital, of the 11 isolates analysed, 9 were MDR isolates, and 2 isolates showed no phenotypic resistance. The 2 isolates were included to assess the possibility of carrying resistance determinants despite limited phenotypic resistance. For real-time PCR (qPCR), 18 isolates were shipped to Inqaba Biotech Genomic Company Africa Ltd in South Africa; of them, 13 were MDR isolates (three with 5 classes, eight with 4, and two with 3). The remaining 8 isolates exhibited limited phenotypic resistance. 5 isolates were included in both conventional PCR and qPCR analysis to compare results between methods.

We selected isolates based on phenotypic resistance to maximize clinically relevant resistance while working within available resources. However, phenotypic resistance does not necessarily correspond directly to the presence or expression of a particular resistance gene. Phenotypically susceptible isolates may harbor silent or unexpressed resistance genes. MDR phenotypes may also result from resistance mechanisms other than the specific genes investigated in our study. So, detection of *blaCTX-M, blaTEM, tetA,* and *mecA* was used to characterize selected resistance determinants and was not considered an exhaustive molecular explanation of the observed phenotypic resistance, gene-detection frequencies were also not treated as explicit prevalence estimates or subjected to population-level inference. Conventional PCR targeted *blaTEM, blaCTX-M,* and *mecA*, and real-time PCR targeted *blaTEM, blaCTX-M-15, tetA,* and *mecA*. The *mecA* gene was investigated only among the relevant *Staphylococcus* isolates.

#### 2.8.3 Selection of antimicrobial resistance genes

The β-lactamase genes *bla*TEM and *bla*CTX-M/*bla*CTX-M-15 were selected as determinants associated with β-lactam resistance, including resistance to extended-spectrum cephalosporins; *tetA* was selected as a determinant associated with tetracycline resistance; and *mecA* was selected as a determinant associated with methicillin resistance. Molecular testing was performed for these selected resistance genes and was not intended to characterize all possible genetic mechanisms underlying the observed resistance phenotypes.

#### 2.8.4 Conventional PCR

Primer sequences, expected amplicon sizes, and annealing temperatures for conventional PCR are listed in Table 2. Each PCR run included a positive control containing DNA known to carry the respective target gene to monitor amplification performance. A negative/no-template control was not included in the conventional PCR runs.

**Table 2:**
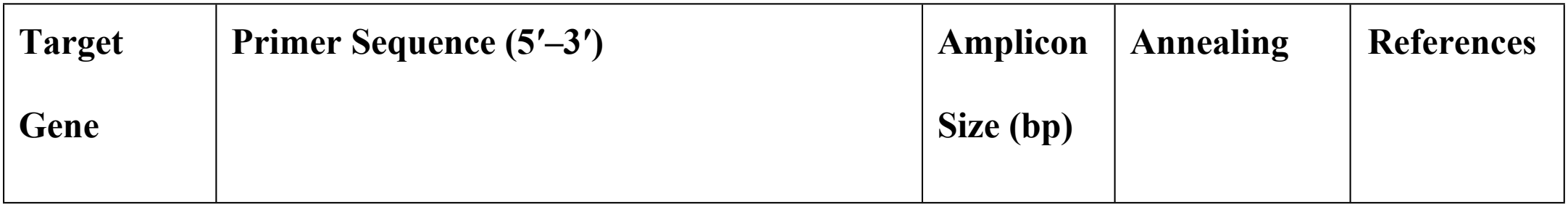
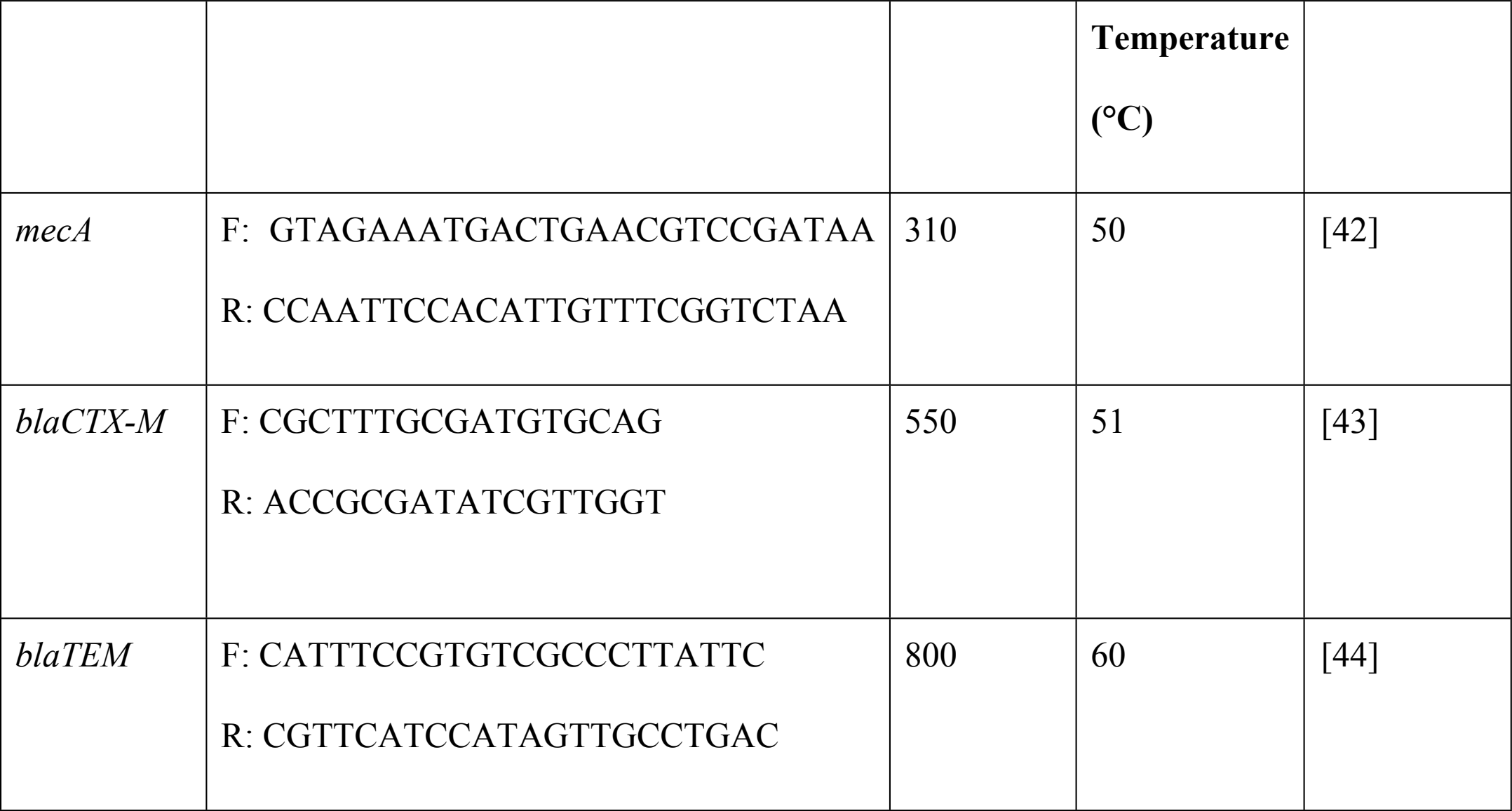
Sequence of Target genes, oligonucleotide primers, and Annealing Temperature used for the detection of Antibiotic Resistance Genes using conventional PCR.

PCR reactions were prepared in a total volume of 25 µL containing 2.5 µL of 10× reaction buffer, 0.5 µL of dNTPs, 0.25 µL of Taq DNA polymerase (New England Biolabs), 0.5 µL each of forward and reverse primers, 4.0 µL of DNA template, and 16.75 µL of RNase-free water. Amplification was performed using a Multigene Optimax thermal cycler. Amplification consisted of initial denaturation at 95°C for 3 minutes, followed by 40 cycles of denaturation at 95°C for 30 seconds, primer-specific annealing for 30 seconds, and extension at 72°C for 1 minute, followed by final extension at 72°C for 5 minutes.

PCR products were resolved by electrophoresis on 1.5% agarose gels prepared in 1× Tris-borate-EDTA buffer and stained with SafeView™ nucleic acid stain. A 100-bp DNA ladder (New England Biolabs) was used to estimate amplicon size. Electrophoresis was performed at 200 V and 80 mA for 30 minutes; afterward, amplified products were visualized using a Gene-Flash transilluminator. A target was considered detected when an amplification product corresponding to the expected amplicon size was observed.

#### 2.8.5 Real-time PCR

Real-time PCR was performed on 18 selected isolates for detection of *bla*TEM, *bla*CTX-M-15, *tetA*, and *mecA*. Testing for *mecA* was restricted to *Staphylococcus* isolates. These were shipped to Inqaba Biotec Genomic Company Africa Ltd in South Africa for ARG detection. Reactions were performed in duplicate, and the mean quantification cycle (Cq) value was calculated for each target. A mean Cq value of ≤35 was considered positive for target detection, and amplification above this threshold was considered negative. No-template controls (NTCs) were included in each qPCR assay. Amplification and melt-curve profiles were evaluated to distinguish target amplification from non-specific amplification, including primer-dimer formation. The sequence of Target genes, oligonucleotide primers, and PCR conditions used for the detection of Antibiotic Resistance Genes using real-time Polymerase Chain Reaction is given in Table 3.

**Table 3:**
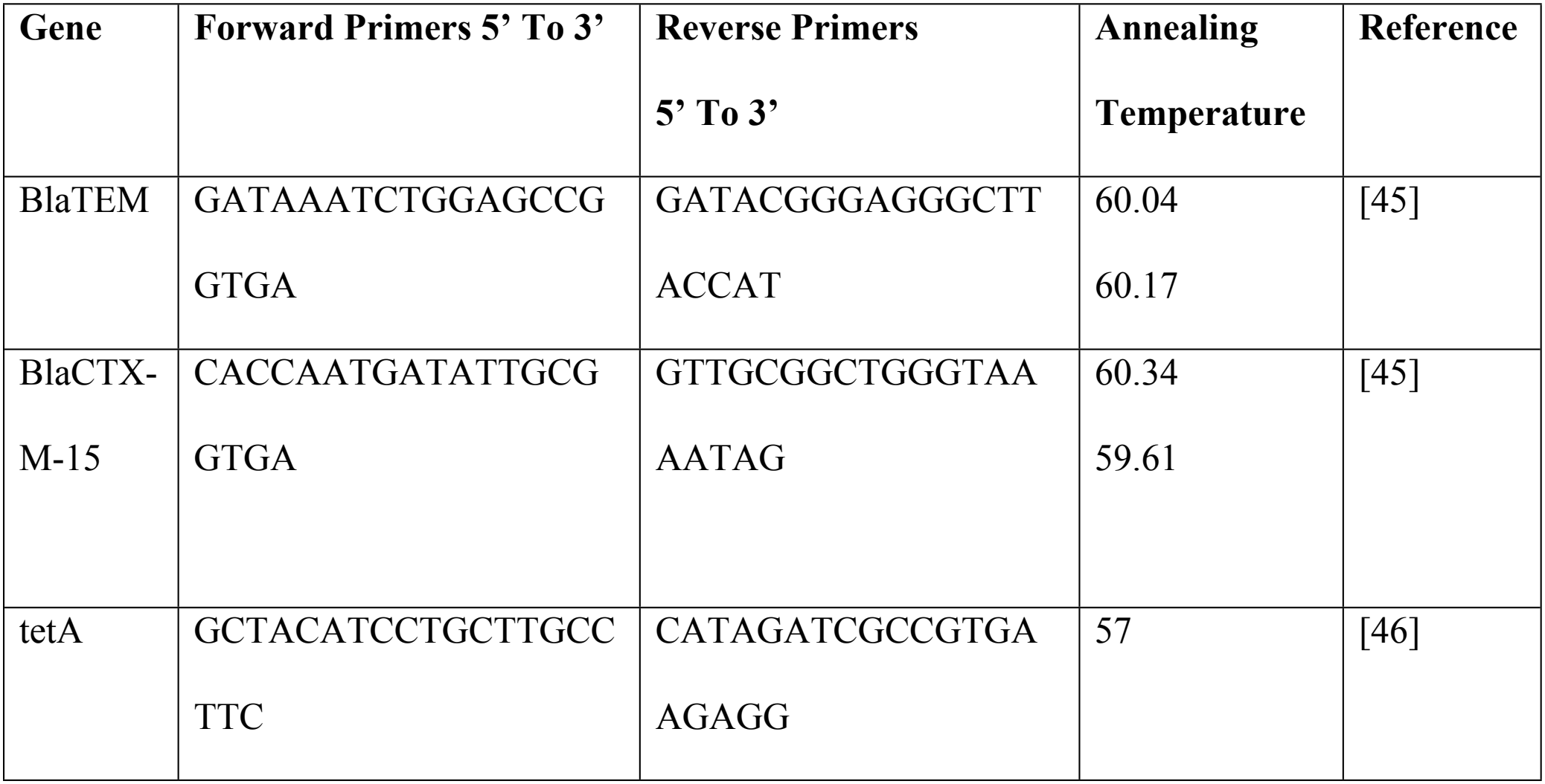
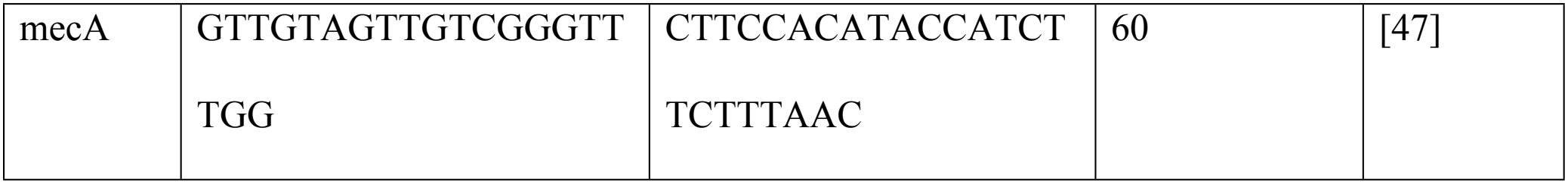
Sequence of Target genes, oligonucleotide primers, and PCR conditions used for the detection of Antibiotic Resistance Genes using real-time PCR.

### 2.9 Quality Control

Quality control was implemented throughout specimen collection, transportation, microbiological and molecular analyses. Participants received instructions for collecting clean-catch midstream urine to minimize specimen contamination. Specimens were labelled with unique identification codes; laboratory records were cross-checked against specimen identification codes to prevent misidentification. Culture media were prepared according to manufacturers’ instructions and were tested for sterility and performance. Incubator and refrigerator temperatures were routinely monitored. To maximize safety, handling and processing of samples were done using personal protective equipment such as gloves and laboratory coats.

For antimicrobial susceptibility performance testing, we used *Escherichia coli ATCC 25922 and Staphylococcus aureus ATCC 25923* as quality-control organisms in accordance with Clinical and Laboratory Standards Institute (CLSI) guidelines. [28]

Conventional PCR assays included positive controls containing DNA known to carry the respective target genes. Amplified products were evaluated against a 100-bp DNA ladder to confirm expected amplicon sizes. (New England Biolabs) DNA ladder was used as a size standard. [8], The gene was verified by band size, as described by Khehra et al. [48]. For real-time PCR, reactions were performed in duplicate, and no-template controls were included to monitor potential contamination and non-specific amplification. Amplification curves and melting peak profiles were used when interpreting qPCR results to confirm the presence of gene determinants.

### Data management and statistical analysis

Questionnaire and laboratory data were entered into Microsoft Excel, checked for completeness and consistency, and analysed using R version 4.4.1. Descriptive statistics, including frequencies and percentages, were used to summarize participant characteristics, culture positivity, bacterial species distribution, antimicrobial susceptibility patterns, and multidrug resistance. Culture positivity was calculated as the proportion of urine specimens meeting the prespecified study threshold of ≥10⁴ CFU/mL among all specimens examined. Antimicrobial resistance proportions were calculated using the number of isolates tested against the relevant antimicrobial agent as the denominator.

Associations between participant characteristics and culture positivity were assessed using Pearson’s chi-square test or Fisher’s exact test. Associations between participant characteristics and multidrug resistance were also examined among culture-positive participants. Statistical significance was determined at p < 0.05, with a 95% confidence interval used.

Molecular findings were summarized using descriptive statistics including frequencies, means, and percentages for each target gene. For real-time PCR, mean quantification cycle (Cq) values were calculated from running duplicate reactions. Because isolates were purposively selected for molecular analysis, gene-detection frequencies are for the tested isolates and not as conclusive population-level prevalence estimates.

#### 2.10.1 Data Analysis for the prevalence of bacteria in urine

Descriptive statistics such as frequencies and percentages were used to summarize demographic characteristics of participants, the prevalence of culturable urinary bacteria, and summarize the distribution of isolated bacterial species. Inferential statistics, including Chi-square and Fisher’s exact tests, were applied to compare prevalence rates of isolates across demographic categories. Calculations were performed at 95% CI, in R version 4.4.1. Data were presented in tables and pie charts.

#### 2.10.2 Data Analysis for Antibiotic Susceptibility Testing

Descriptive statistics summarized the proportion of resistant isolates for each antibiotic class. Antimicrobial patterns were determined according to zones of inhibition by the Kirby-Bauer technique. The diameter of the zone of inhibition around the disc was measured using a calibrated ruler, and isolates were classified as sensitive, intermediate, and resistant based on the diameter of bacterial inhibition according to Clinical and Laboratory Standards Institute guidelines. [23].

#### 2.10.3 Data Analysis for Antimicrobial Resistance Genes

Descriptive statistics; frequencies, means, and percentages were used to describe the distribution of detected antimicrobial resistance genes. The amplification curves and melting peaks showed successful target amplification and assay performance for qPCR, and gel electrophoresis was used to confirm amplification in conventional PCR.

### 2.11 Ethical Considerations

#### Ethics approval and informed consent

Ethical approval for the study was obtained from the Mbarara University of Science and Technology Research Ethics Committee (MUST-REC), approval number MUST-2025-547. The study was conducted in accordance with the principles of the Declaration of Helsinki. Written informed consent was obtained from all participants before enrolment and data collection. Participants’ identities were protected through the use of coded identifiers, and no personally identifying information is reported in the manuscript.

#### Consent for publication

does not apply to our study because the manuscript contains no personally identifiable participant information or images. Participation was completely voluntary; participants were informed of the study objectives, procedures, potential risks and benefits, confidentiality steps taken, and their right to withdraw without penalty.

Participant privacy was maintained during recruitment and urine specimen collection. Specimens and corresponding questionnaire data were given unique identification codes, and no personal identifiers like individual names were included in laboratory records and datasets. Urinalysis and routine culture findings were communicated privately to participants who had consented to receive their urinalysis and routine culture and sensitivity analysis results. Participants with potentially clinically relevant findings were advised to seek appropriate medical evaluation.

Urine collection was carried out in clean, private rooms within the university residences or hostel rooms to ensure privacy and confidentiality were maintained, with only one participant at a time. Quality sample collection was ensured by detailed step-by-step training on proper urine collection techniques to reduce contamination risk. Adequate training and clear instructions were given to ensure correct sample collection. Clean, sterile containers and necessary hygiene materials, like tissue, were provided for each participant. All procedures complied with infection prevention and control standards. A trained research assistant from the Faculty of Medicine, year 5, and the microbiology Lab technician of MUST were involved in sample collection to ensure participant comfort. A medical laboratory technician and the trained medical assistant oversaw sample collection, ensured adherence to clinical standards, and addressed any immediate participant concerns. The anticipated risks were minimal; risk mitigation strategies included ensuring that sufficient potable water and tissue paper were provided during sample collection for hygiene purposes in case of water shortage.

Participants received an informative flier on urinary tract infections, providing prevention tips, early detection signs, and guidance on when to seek medical care as part of the benefits of this study. Electronic research data were stored in password-protected files, while physical records were maintained in locked cabinets accessible only to authorized research personnel. Study findings were reported in aggregate form to protect participant confidentiality. Research findings were not used as a substitute for clinical diagnosis or treatment. Data were used solely for academic purposes.

## 3. Results

### 3.1. Prevalence of Significant Bacterial Growth in Urine among healthy females

#### 3.1.1 Participant characteristics and urine culture positivity

A total of 325 apparently healthy female undergraduate students participated in the study. Most participants were aged 21-23 years (266/325, 81.8%), followed by those aged 24-26 years (32/325, 9.8%), 18-20 years (25/325, 7.7%), and ≥27 years (2/325, 0.6%). Participants were selected from six faculties; the largest proportions were from Business and Management Sciences (94/325, 28.9%) and Medicine (87/325, 26.8%). Most participants were in their second year of their studies (175/325, 53.8%), followed by third-year students (73/325, 22.5%), first-year students (69/325, 21.2%), and fourth-year students (8/325, 2.5%).

#### 3.1.2 Factors associated with Significant Bacterial Growth in Urine among healthy females

Bivariate analysis was used to identify statistically significant associations between urine culture positivity, and these were: urination frequency (p = 0.001), reported UTI episodes during the preceding 12 months (p = 0.026), previous antibiotic use (p = 0.001), and unprescribed use of antibiotics (p = 0.002). Among the culture-positive participants, 38/57 (66.7%) reported previous antibiotic use, compared with 112/268 (41.8%) of culture-negative participants. 41/57 (71.9%) culture-positive participants used unprescribed antibiotics, compared with 153/268 (57.1%) culture-negative participants. No statistically significant associations were observed between culture positivity and faculty (p = 0.085), age group (p = 0.780), or year of study (p = 0.285). The distributions of participant characteristics and behavioural factors according to cultural positivity are presented in Table 4.

**Table 4.**
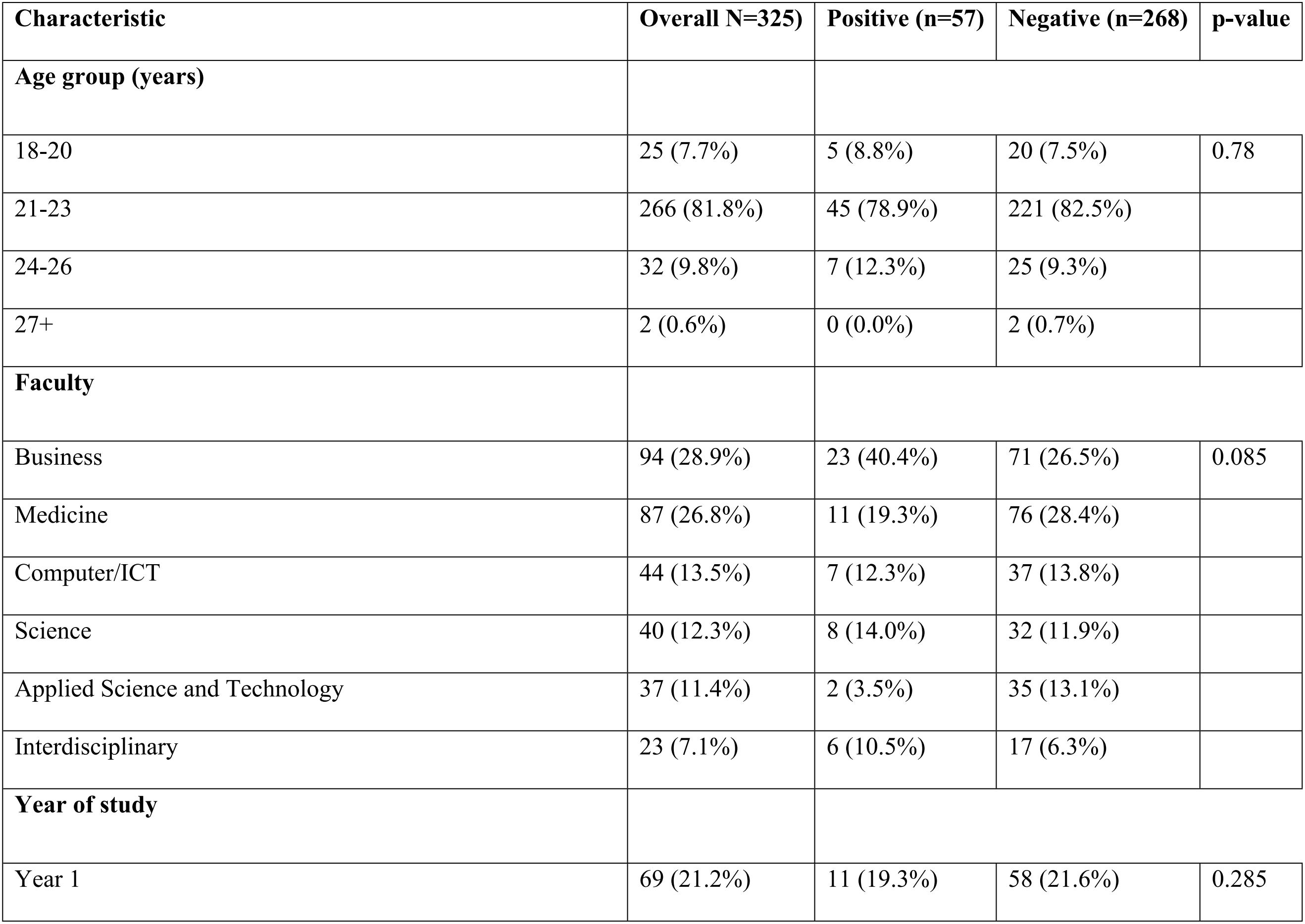
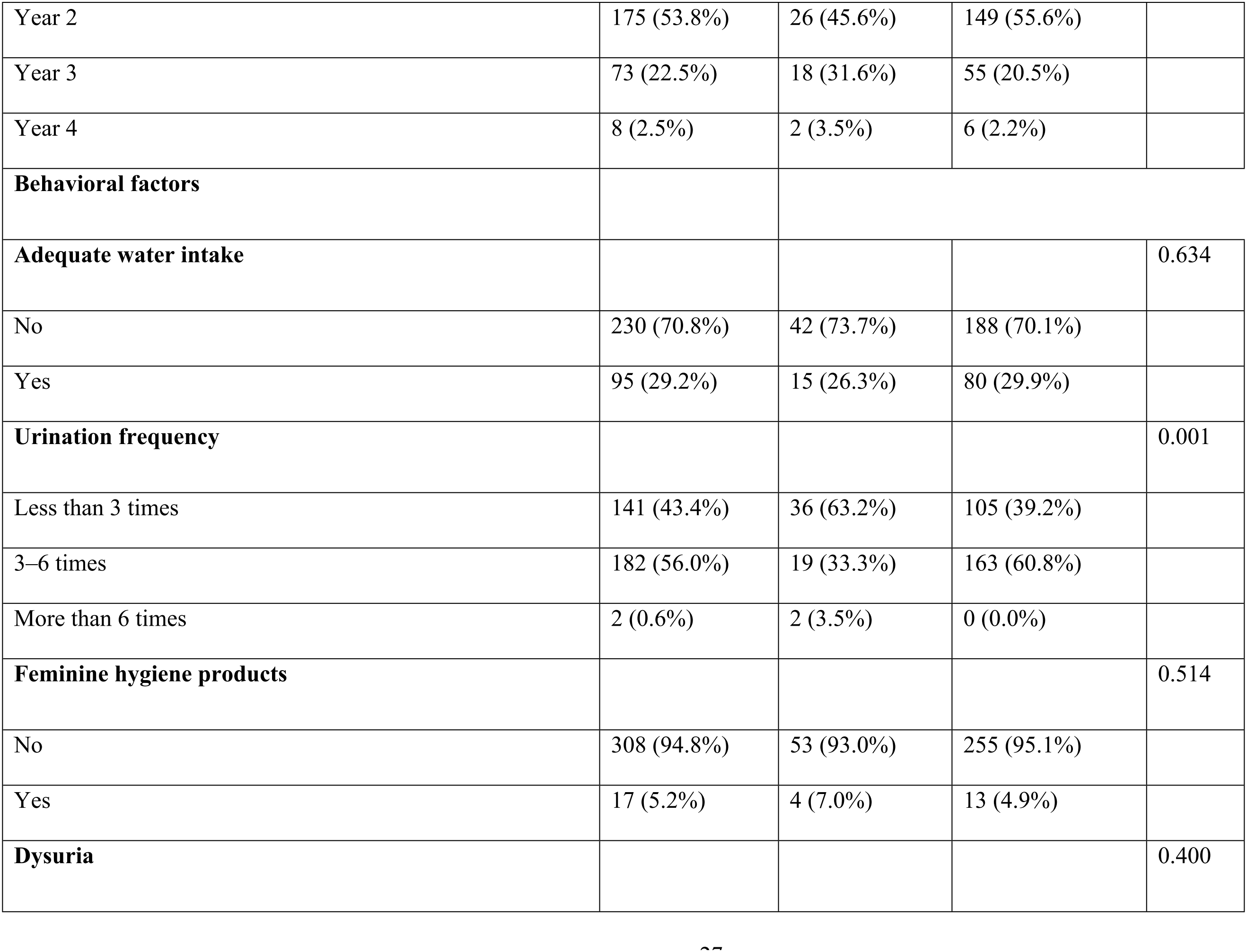
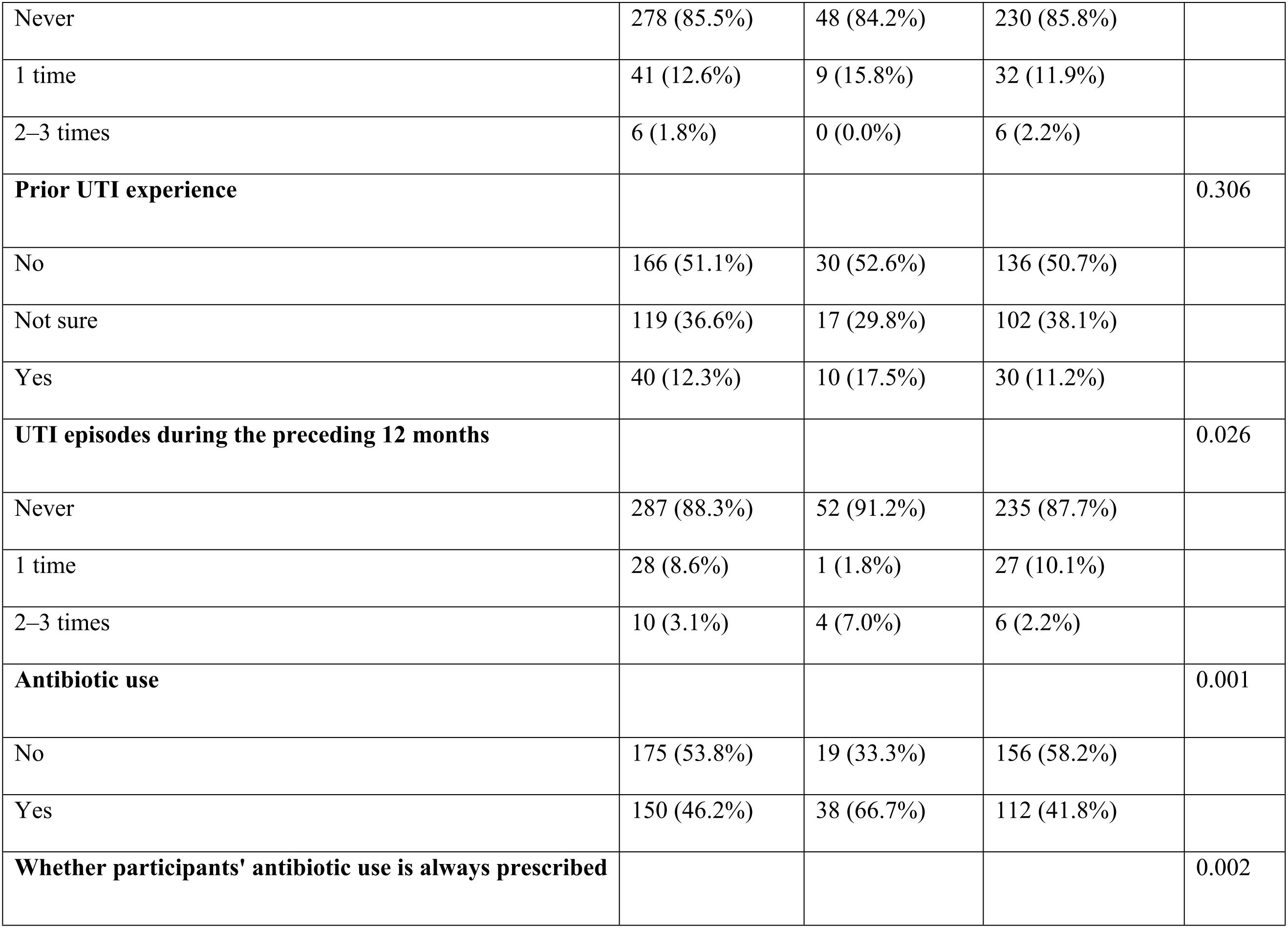
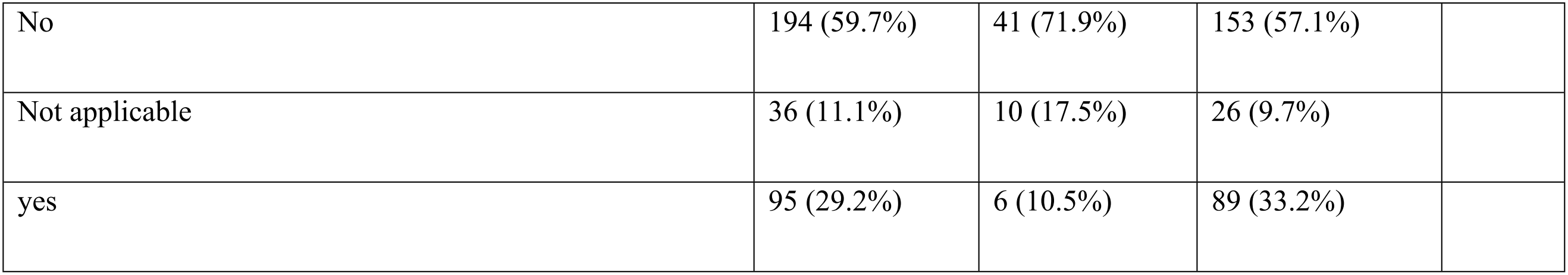
Participant Characteristics and, bacterial culture positivity and associations.

Of the 325 urine specimens cultured, 57 met the study’s threshold for culture positivity (≥10⁴ CFU/mL) (17.5%; 95% CI: 13.6-21.9%), while 268 (82.5%) did not as shown in Fig. 2. Culture positivity varied across faculties, ranging from 5.4% (2/37) among students in Applied Science and Technology to 26.1% (6/23) among students in Interdisciplinary Studies. Table 4 shows participant characteristics and their associations with culture positivity.

**Fig. 2:**
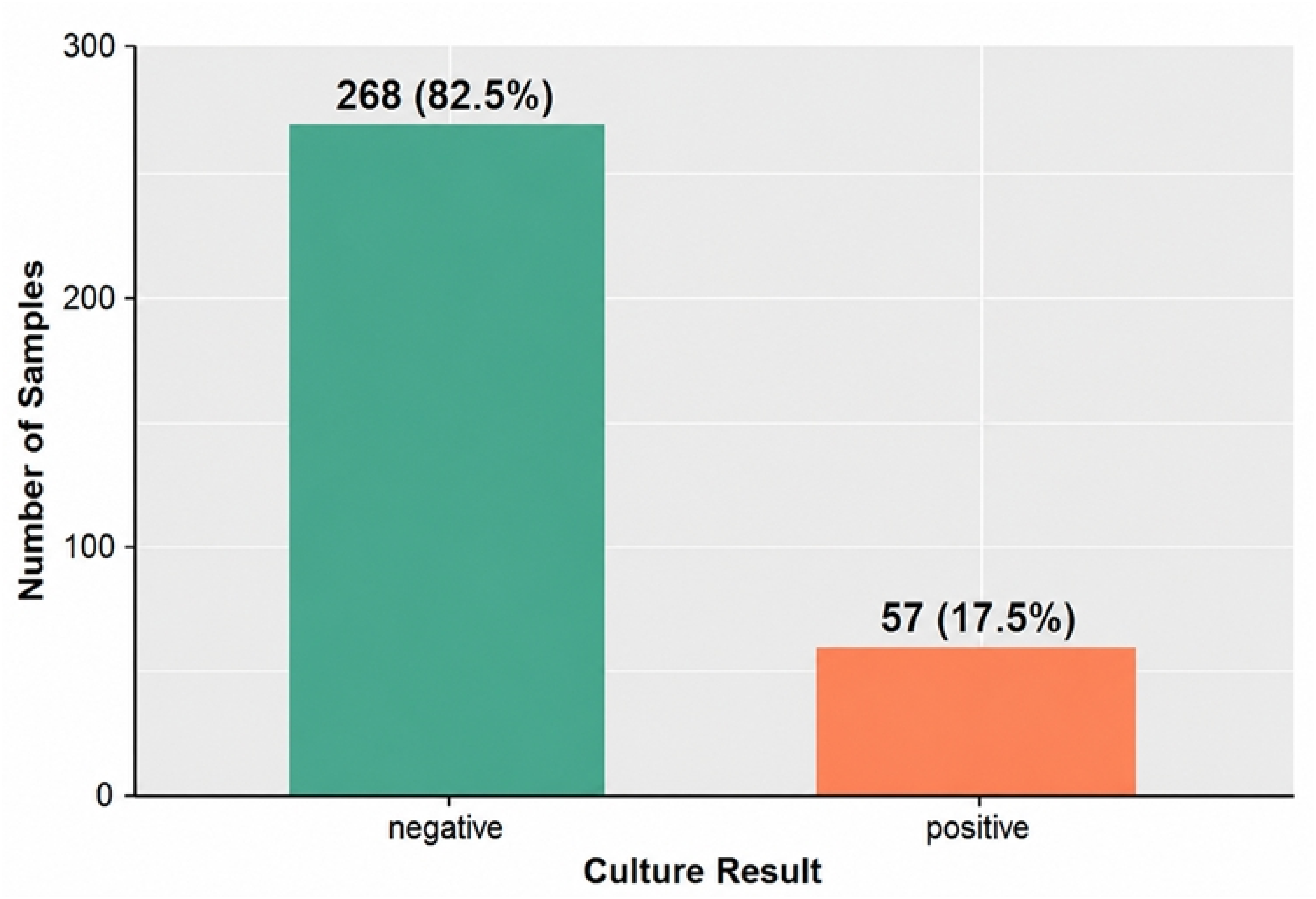
Prevalence of significant bacterial growth in the urine of healthy females.

#### 3.1.3 Distribution of Bacterial Isolates

9 bacterial species were isolated from the 57 culture-positive urine specimens. *Escherichia coli* was the predominant isolate (17/57, 29.8%), followed by *Staphylococcus aureus* (15/57, 26.3%) and *Klebsiella pneumoniae* (12/57, 21.1%). Other isolates identified included *Enterobacter agglomerans* (4/57, 7.0%), *Klebsiella oxytoca* (3/57, 5.3%), *Proteus mirabilis* (2/57, 3.5%), *Pseudomonas aeruginosa* (2/57, 3.5%), *Proteus vulgaris* (1/57, 1.8%), and *Citrobacter freundii* (1/57, 1.8%). Gram-negative bacteria accounted for 42/57 isolates (73.7%), while Gram-positive bacteria accounted for 15/57 (26.3%). The distribution of bacterial species is shown in Fig. 3.

**Fig 3:**
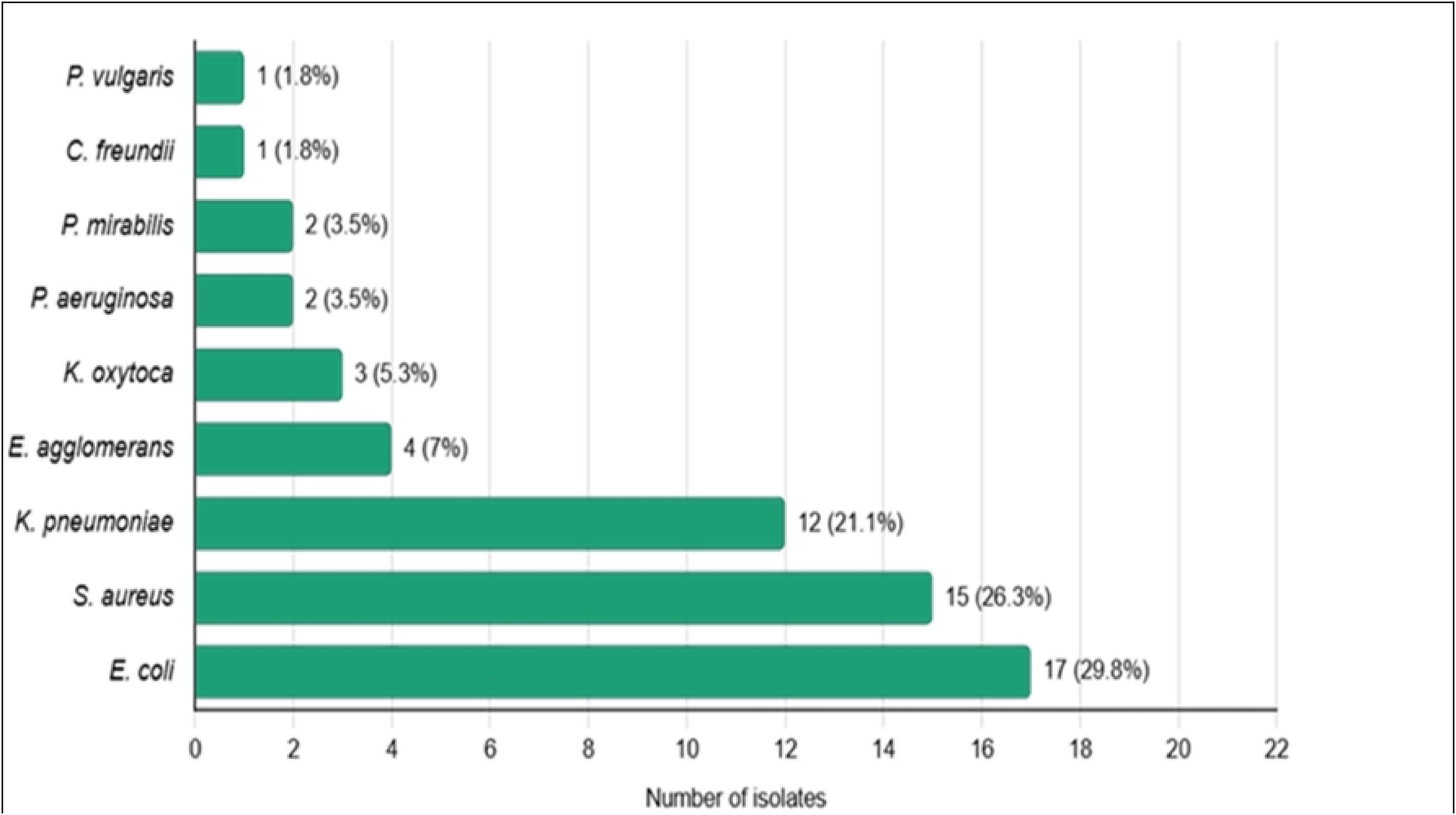
Distribution of bacterial isolates identified from culture-positive urine specimens.

### 3.2 The antimicrobial resistance patterns of the identified bacteria in urine among apparently healthy females

#### 3.2.1 Antimicrobial resistance patterns

Antimicrobial susceptibility testing revealed varying resistance patterns among the 57 bacterial isolates. The highest resistance was seen against trimethoprim-sulfamethoxazole (29/57, 50.9%), followed by the penicillin class (26 isolates, 45.6%) and tetracyclines (21/57, 36.8%). Resistance to nitrofurantoin and chloramphenicol was seen in 13 (22.8%) and 12 (21.1%) isolates, respectively. Lower resistance was seen against fluoroquinolones and macrolides. Vancomycin disk diffusion showed resistance in 4 of the 15 *Staphylococcus aureus* isolates (26.7%) tested. However, minimum inhibitory concentration (MIC) testing was not carried out to confirm Vancomycin findings. So, the results were considered preliminary and not conclusive for vancomycin resistance. The antimicrobial resistance by drug class is shown in Table 5.

**Table 5:** The distribution of Antibiotic Resistance by antibiotic class.

| **Drug Class** | **Drugs Included** | **Resistant (n)** | **Percentage (%)** |
|---|---|---|---|
| Folate inhibitors | SXT | 29 | 50.9 |
| Penicillin | AMP, PEN | 26 | 45.6 |
| Tetracyclines | TET | 21 | 36.8 |
| Nitrofurans | NIT | 13 | 22.8 |
| Phenicol’s | CL | 12 | 21.1 |
| Cephalosporins | CRO, CEFO, CEFO-CLAV | 10 | 17.5 |
| Fluoroquinolones | CIP | 9 | 15.8 |
| Macrolides | ERY | 9 | 15.8 |
| glycopeptides | VANC | 4 | 26.7; MIC testing not performed |

#### 3.2.2 Multi-Drug Resistance among Isolates

We defined multidrug resistance (MDR) as resistance to at least one antimicrobial agent in three or more antimicrobial categories [27]. 24 of 57 bacterial isolates (42.1%) were reported as MDR; the remaining 33 isolates (57.9%) were non-MDR.

MDR varied across bacterial species; all *Pseudomonas aeruginosa* (2/2, 100%) and *Proteus vulgaris* (1/1, 100%) isolates showed MDR. Among isolated species with high frequencies, MDR was most seen in *Staphylococcus aureus* (8/15, 53.3%), followed by *Enterobacter agglomerans* (2/4, 50.0%), *Escherichia coli* (6/17, 35.3%), *Klebsiella pneumoniae* (4/12, 33.3%), and *Klebsiella oxytoca* (1/3, 33.3%). No MDR was seen among *Proteus mirabilis* (0/2) or *Citrobacter freundii* (0/1) isolates. The distribution of MDR by bacterial species is shown in Table 6.

**Table 6:**
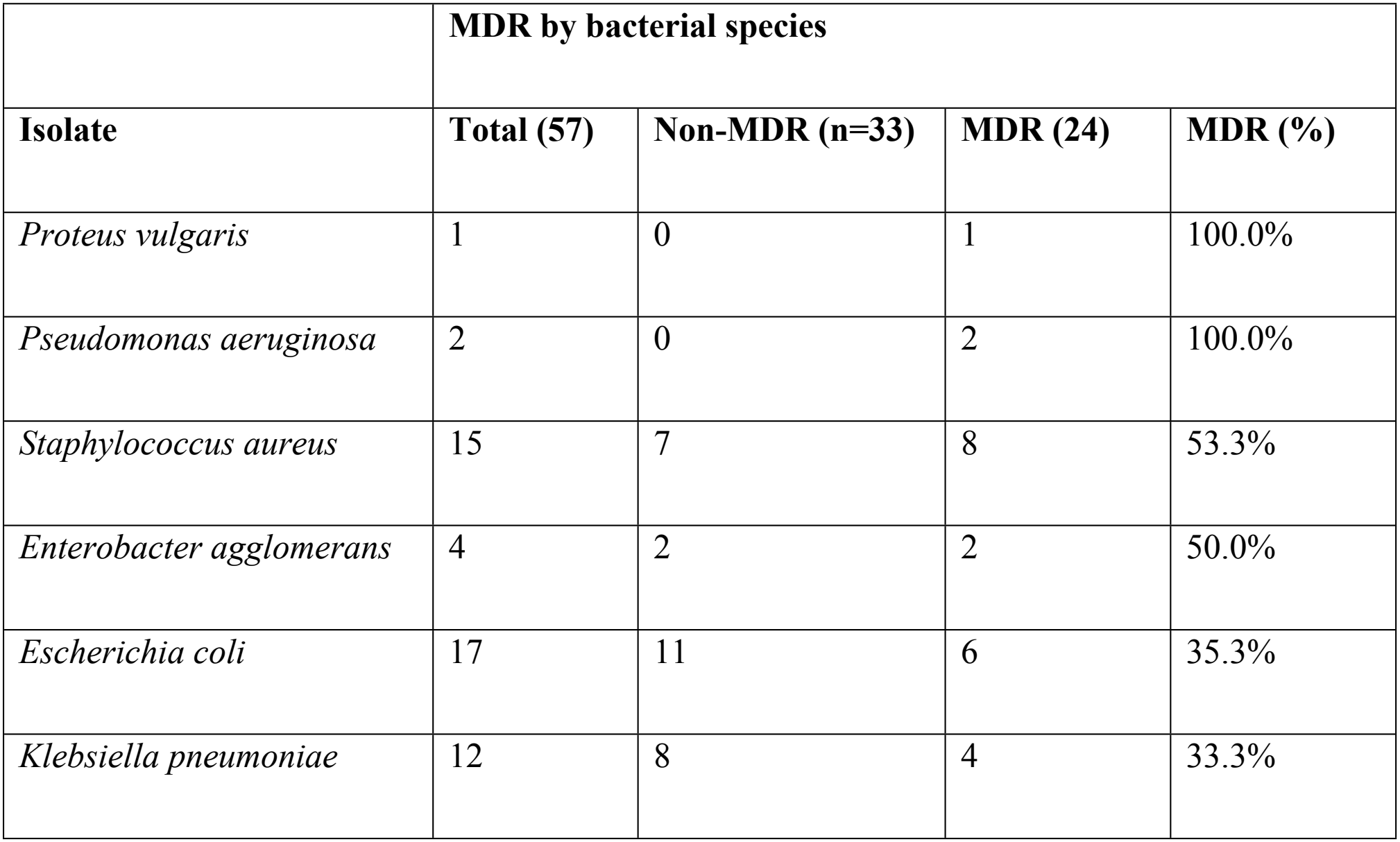
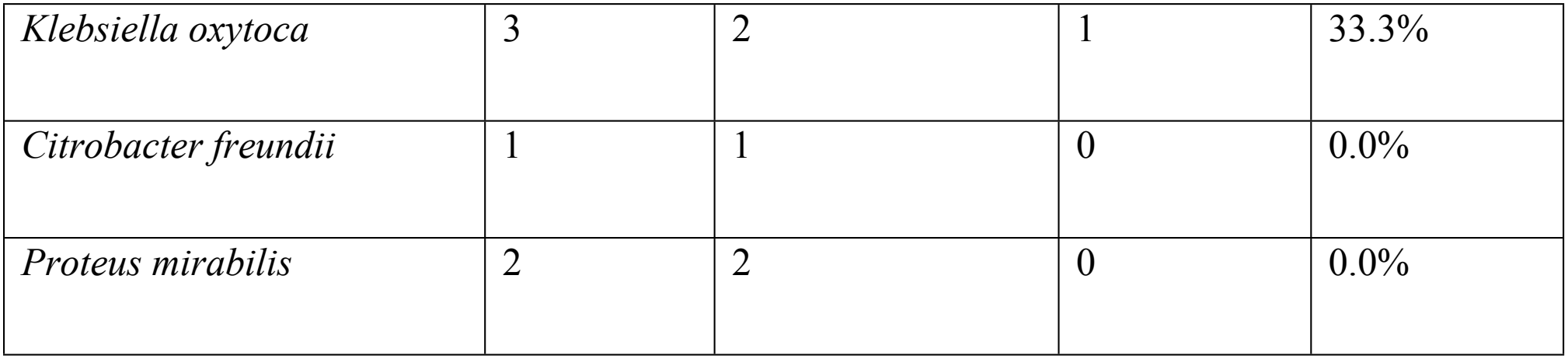
The distribution of MDR status by bacterial species.

|  | **MDR by bacterial species** |  |  |  |
| **Isolate** | **Total (57)** | **Non-MDR (n=33)** | **MDR (24)** | **MDR (%)** |
|---|---|---|---|---|
| *Proteus vulgaris* | 1 | 0 | 1 | 100.0% |
| *Pseudomonas aeruginosa* | 2 | 0 | 2 | 100.0% |
| *Staphylococcus aureus* | 15 | 7 | 8 | 53.3% |
| *Enterobacter agglomerans* | 4 | 2 | 2 | 50.0% |
| *Escherichia coli* | 17 | 11 | 6 | 35.3% |
| *Klebsiella pneumoniae* | 12 | 8 | 4 | 33.3% |
| *Klebsiella oxytoca* | 3 | 2 | 1 | 33.3% |
| *Citrobacter freundii* | 1 | 1 | 0 | 0.0% |
| *Proteus mirabilis* | 2 | 2 | 0 | 0.0% |

#### 3.2.3 Resistance per Species per Drug Class

The resistance patterns varied among bacterial species; *Escherichia coli* showed resistance against trimethoprim-sulfamethoxazole in 11/17 isolates (64.7%), tetracyclines in 8/17 (47.1%), and cephalosporins in 6/17 (35.3%).

Among *Staphylococcus aureus* isolates, resistance was seen against penicillins in 12/15 (80.0%), macrolides in 9/15 (60.0%), and trimethoprim-sulfamethoxazole in 8/15 (53.3%).

*Klebsiella pneumoniae* showed resistance to tetracyclines in 5/12 isolates (41.7%), nitrofurantoin in 4/12 (33.3%), and trimethoprim-sulfamethoxazole in 4/12 (33.3%). Table 7 shows Resistance per Species per Drug Class

**Table 7:**
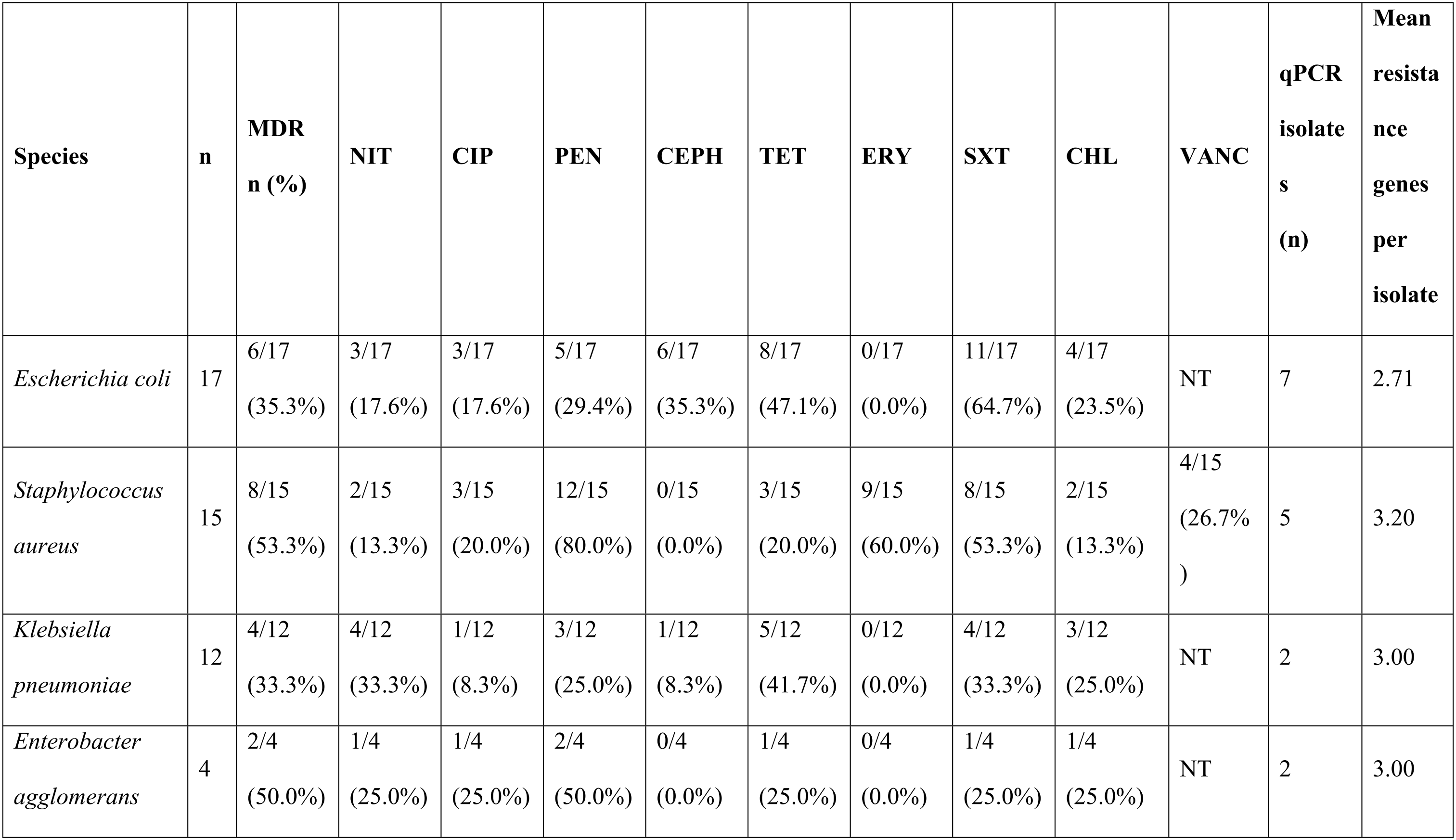
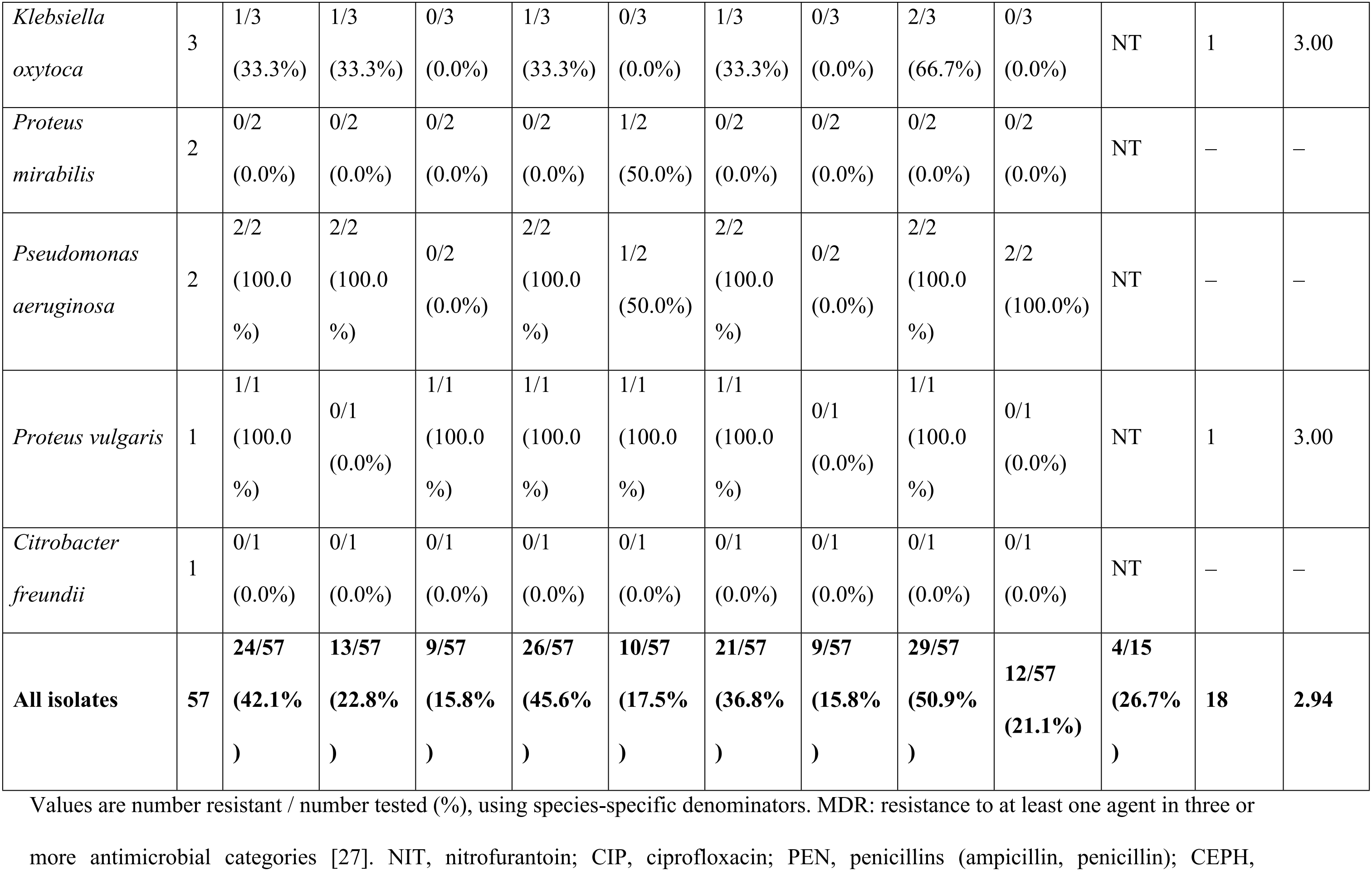
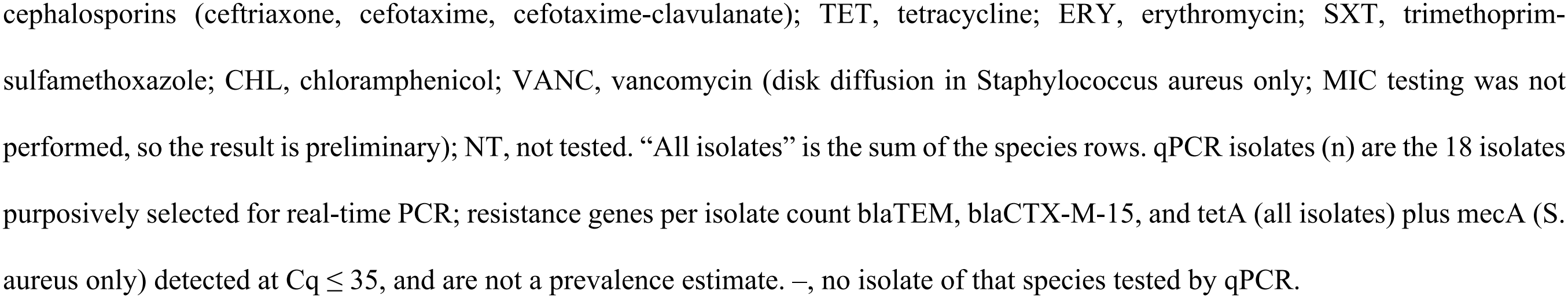
Resistance by antibiotic class, multidrug resistance (MDR) and resistance genes, by bacterial species.

| **Species** | **n** | **MDR n (%)** | **NIT** | **CIP** | **PEN** | **CEPH** | **TET** | **ERY** | **SXT** | **CHL** | **VANC** | **qPCR isolates (n)** | **Mean resistance genes per isolate** |
|---|---|---|---|---|---|---|---|---|---|---|---|---|---|
| *Escherichia coli* | 17 | 6/17 (35.3%) | 3/17 (17.6%) | 3/17 (17.6%) | 5/17 (29.4%) | 6/17 (35.3%) | 8/17 (47.1%) | 0/17 (0.0%) | 11/17 (64.7%) | 4/17 (23.5%) | NT | 7 | 2.71 |
| *Staphylococcus aureus* | 15 | 8/15 (53.3%) | 2/15 (13.3%) | 3/15 (20.0%) | 12/15 (80.0%) | 0/15 (0.0%) | 3/15 (20.0%) | 9/15 (60.0%) | 8/15 (53.3%) | 2/15 (13.3%) | 4/15 (26.7%) | 5 | 3.20 |
| *Klebsiella pneumoniae* | 12 | 4/12 (33.3%) | 4/12 (33.3%) | 1/12 (8.3%) | 3/12 (25.0%) | 1/12 (8.3%) | 5/12 (41.7%) | 0/12 (0.0%) | 4/12 (33.3%) | 3/12 (25.0%) | NT | 2 | 3.00 |
| *Enterobacter agglomerans* | 4 | 2/4 (50.0%) | 1/4 (25.0%) | 1/4 (25.0%) | 2/4 (50.0%) | 0/4 (0.0%) | 1/4 (25.0%) | 0/4 (0.0%) | 1/4 (25.0%) | 1/4 (25.0%) | NT | 2 | 3.00 |
| *Klebsiella oxytoca* | 3 | 1/3 (33.3%) | 1/3 (33.3%) | 0/3 (0.0%) | 1/3 (33.3%) | 0/3 (0.0%) | 1/3 (33.3%) | 0/3 (0.0%) | 2/3 (66.7%) | 0/3 (0.0%) | NT | 1 | 3.00 |
| *Proteus mirabilis* | 2 | 0/2 (0.0%) | 0/2 (0.0%) | 0/2 (0.0%) | 0/2 (0.0%) | 1/2 (50.0%) | 0/2 (0.0%) | 0/2 (0.0%) | 0/2 (0.0%) | 0/2 (0.0%) | NT | – | – |
| *Pseudomonas aeruginosa* | 2 | 2/2 (100.0%) | 2/2 (100.0%) | 0/2 (0.0%) | 2/2 (100.0%) | 1/2 (50.0%) | 2/2 (100.0%) | 0/2 (0.0%) | 2/2 (100.0%) | 2/2 (100.0%) | NT | – | – |
| *Proteus vulgaris* | 1 | 1/1 (100.0%) | 0/1 (0.0%) | 1/1 (100.0%) | 1/1 (100.0%) | 1/1 (100.0%) | 1/1 (100.0%) | 0/1 (0.0%) | 1/1 (100.0%) | 0/1 (0.0%) | NT | 1 | 3.00 |
| *Citrobacter freundii* | 1 | 0/1 (0.0%) | 0/1 (0.0%) | 0/1 (0.0%) | 0/1 (0.0%) | 0/1 (0.0%) | 0/1 (0.0%) | 0/1 (0.0%) | 0/1 (0.0%) | 0/1 (0.0%) | NT | – | – |
| **All isolates** | **57** | **24/57 (42.1%)** | **13/57 (22.8%)** | **9/57 (15.8%)** | **26/57 (45.6%)** | **10/57 (17.5%)** | **21/57 (36.8%)** | **9/57 (15.8%)** | **29/57 (50.9%)** | **12/57 (21.1%)** | **4/15 (26.7%)** | **18** | **2.94** |

Values are number resistant / number tested (%), using species-specific denominators. MDR: resistance to at least one agent in three or more antimicrobial categories [27]. NIT, nitrofurantoin; CIP, ciprofloxacin; PEN, penicillins (ampicillin, penicillin); CEPH, cephalosporins (ceftriaxone, cefotaxime, cefotaxime-clavulanate); TET, tetracycline; ERY, erythromycin; SXT, trimethoprim-sulfamethoxazole; CHL, chloramphenicol; VANC, vancomycin (disk diffusion in Staphylococcus aureus only; MIC testing was not performed, so the result is preliminary); NT, not tested. “All isolates” is the sum of the species rows. qPCR isolates (n) are the 18 isolates purposively selected for real-time PCR; resistance genes per isolate count blaTEM, blaCTX-M-15, and tetA (all isolates) plus mecA (S. aureus only) detected at Cq ≤ 35, and are not a prevalence estimate. –, no isolate of that species tested by qPCR.

#### 3.2.4 Factors associated with multidrug resistance

Among the 57 culture-positive participants, age group was significantly associated with MDR status (p = 0.026). Of the 24 MDR isolates, 23 (95.8%) were reported from participants in the 21-23 age group, and one (4.2%) was from a participant aged 24-26 years. No MDR isolates were obtained among the 5 culture-positive participants aged 18-20 years. No statistically significant associations were seen between MDR status and faculty, year of study, water intake, urination frequency, feminine hygiene product use, reported UTI history, previous antibiotic use, or non-prescription antibiotic use (p > 0.05).

### 3.3 Presence of *blaTEM, blaCTX-M/blaCTX-M-15,* and *mecA* antibiotic resistance genes in bacterial isolates in urine among apparently healthy females

#### 3.3.1 Conventional PCR Results

Eleven bacterial isolates were tested using conventional PCR to detect the presence of *blaTEM*, *blaCTX-M*, and *mecA* resistance genes. Amplification of *blaCTX-M* was seen in one isolate (1/11, 9.1%; isolate 083), observed at an approximately 550-bp amplicon. No amplification corresponding to *blaTEM* was observed in any of the 11 isolates examined.

The *mecA* gene was detected in two isolates (021 and 133), with amplification products of approximately 310 bp. The conventional PCR findings are shown in Fig. 4 and Fig. 5.

**Fig. 4:**
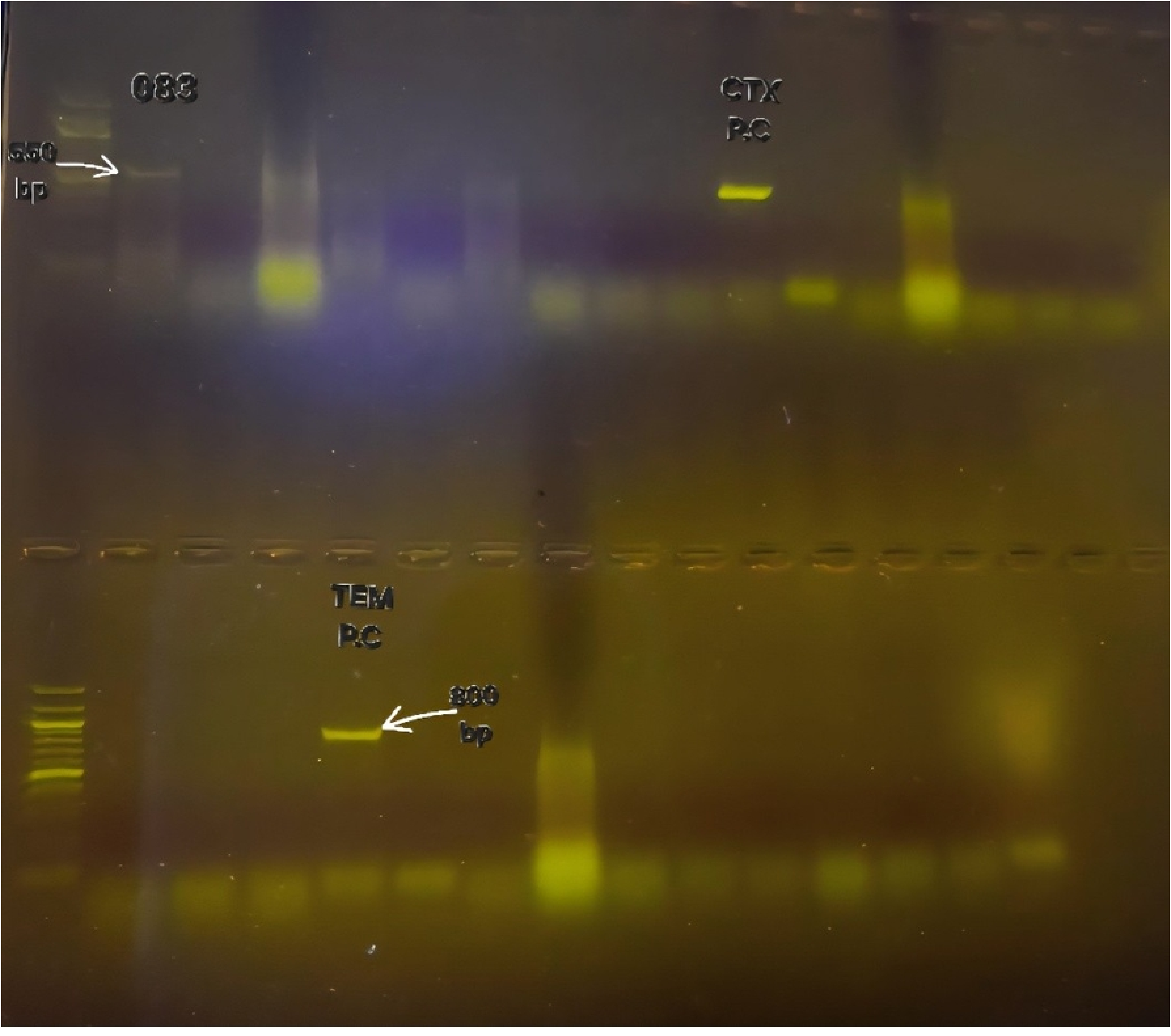
Agarose gel electrophoresis showing amplification of *CTX* and *TEM* genes in Gram-negative isolates.

**Fig 5:**
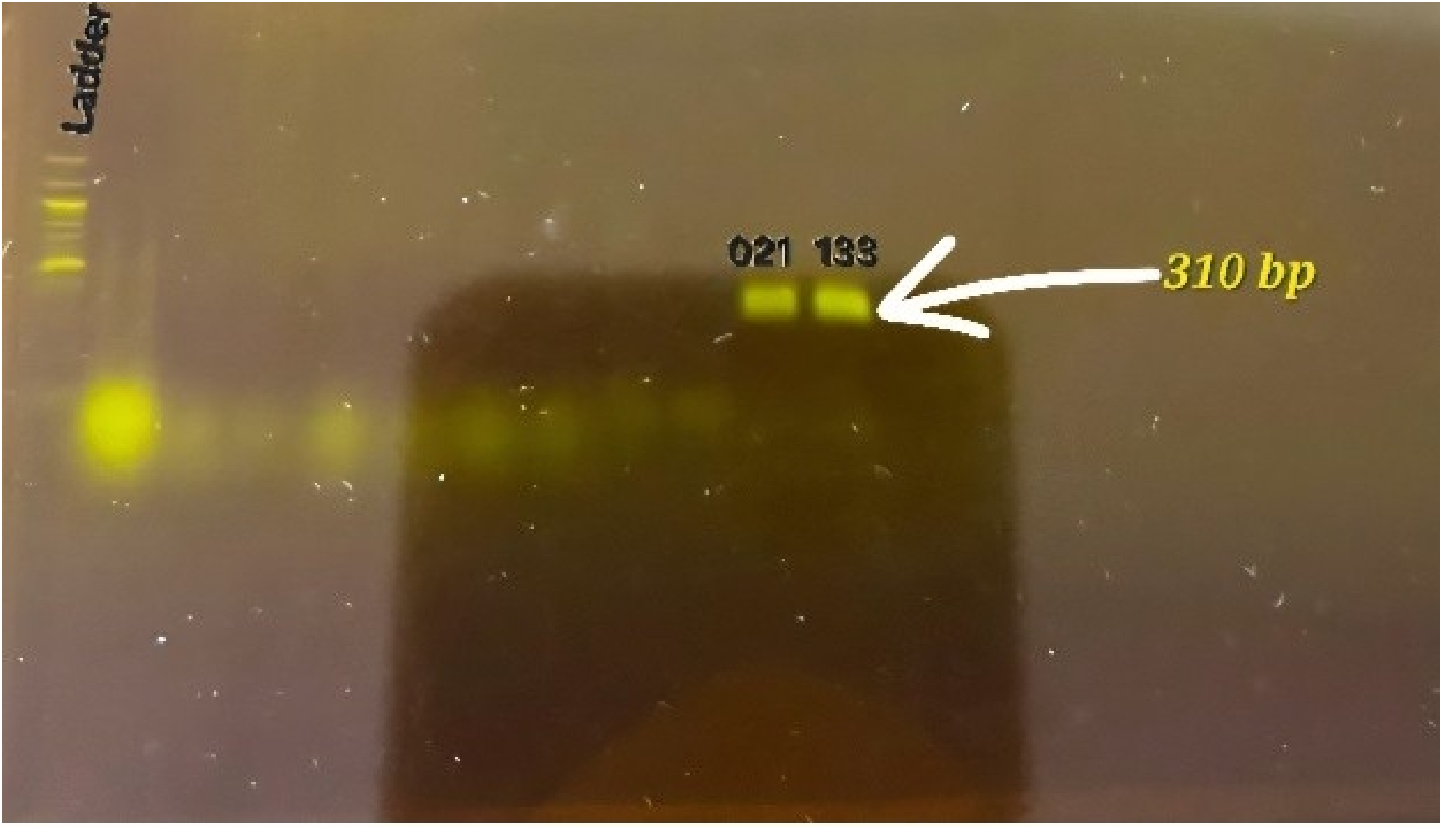
Agarose gel electrophoresis showing amplification of *mecA* gene in Gram-positive isolates (021 and 133).

#### 3.3.2 qPCR Results

##### AMR Gene Detection

18 bacterial isolates were analysed using real-time PCR for the detection of *blaTEM*, *blaCTX-M-15*, and *tetA.* The *blaTEM* gene was detected in all 18 isolates (100.0%), while *blaCTX-M-15* and *tetA* were each detected in 17 of 18 isolates (94.4%). The mean quantification cycle (Cq) values for positive reactions were 25.02 for *blaTEM* (range: 11.15-32.17), 27.88 for *blaCTX-M-15* (range: 14.74-34.02), and 27.36 for *tetA* (range: 13.60-33.25). Co-detection of *blaTEM* and *blaCTX-M-15* was seen occurring in 17 of the 18 isolates (94.4%).

The *mecA* gene was detected in one of four *Staphylococcus aureus-positive* isolates (25.0%), with a Cq value of 31.41. Amplification signals exceeding the predefined positivity threshold of Cq ≤35 were recorded as negative. The distribution of resistance genes and corresponding Cq values is summarized in Table 8.

**Table 8:**
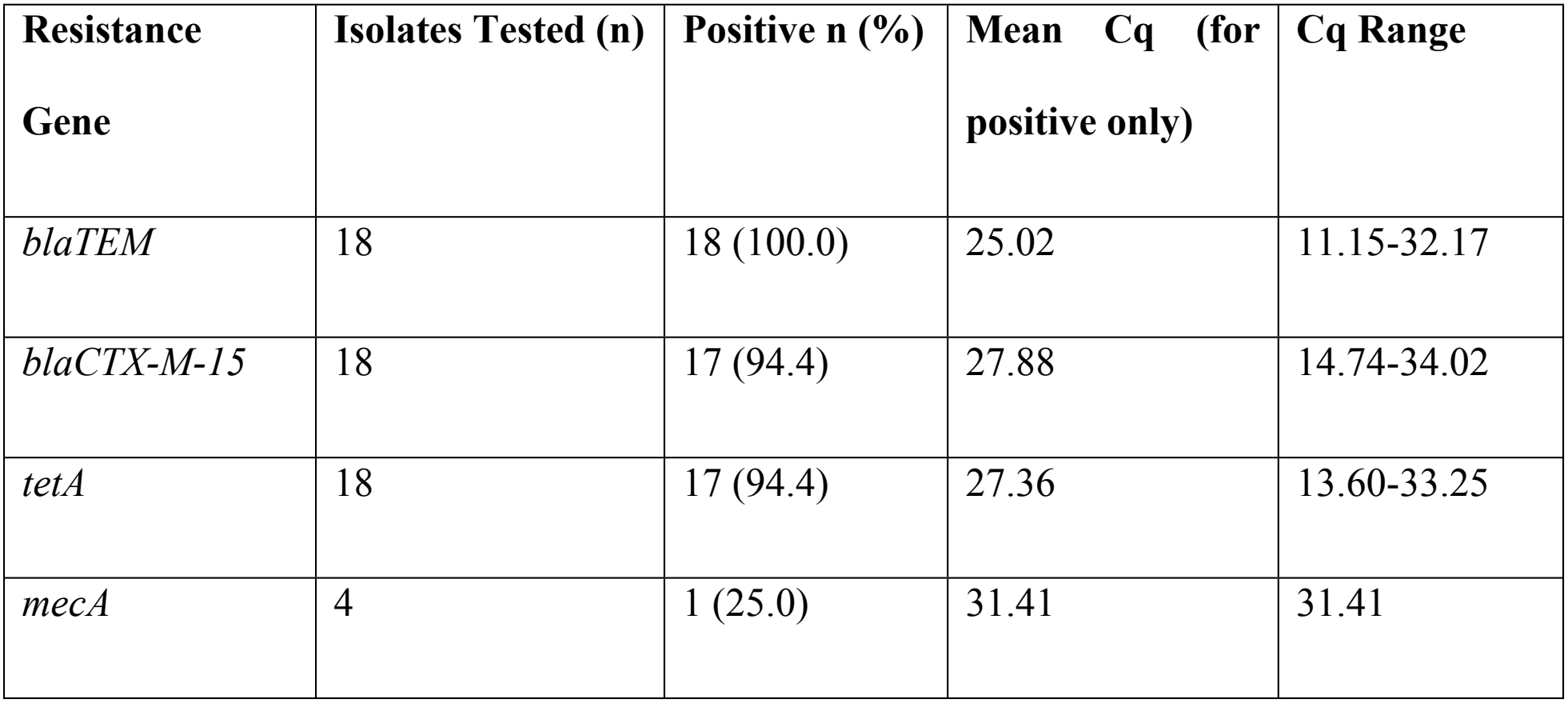
The distribution of resistance genes and their corresponding Cq values.

##### Detection of B-Lactamase Genes *(blaTEM* and *blaCTX-M-15*)

BlaTEM was detected in all 18 isolates tested (100%), with mean Cq values ranging from 11.15 to 32.17 (overall mean Cq = 25.02). Lower Cq values indicate greater quantities of target DNA in the PCR reaction (e.g., isolates 238, *Klebsiella oxytoca* [Cq = 11.15], 87, *Enterobacter agglomerans* [Cq = 14.88], and isolate 194, *Proteus vulgaris* [Cq = 23.95]), while higher Cq values indicate lower quantities. The universal detection of blaTEM across all isolates is consistent with the high prevalence of TEM-type beta-lactamase genes, consistent with the broad phenotypic ampicillin resistance observed by disc diffusion.

BlaCTX-M-15 was detected in 17 of 18 isolates (94.4%); their mean Cq values for positive isolates ranged from 14.74 to 34.02 (mean Cq = 27.88). Isolates 194, *Proteus vulgaris* (Cq = 14.74), and 77, *Enterobacter agglomerans* (Cq = 15.41), showed very low Cq values, suggesting high blaCTX-M-15 gene copy number in these isolates. One isolate (*E. coli,* ID 154) had a mean Cq of 37.50, which exceeded the positivity threshold (Cq > 35) and was therefore recorded as negative. The high prevalence of blaCTX-M-15 was consistent with the high prevalence of phenotypic resistance to third-generation cephalosporins observed during disc diffusion testing.

*tetA* was detected in 17 of 18 isolates (94.4%), with Cq values for positive isolates ranging from 13.60 to 33.25 (mean Cq = 27.36). Isolate 19, *Klebsiella pneumoniae,* had the highest Cq value (33.25, and isolate 9, *Staphylococcus aureus,* had the lowest Cq value (13.60). Isolate 181, *Escherichia coli,* was excluded because its Cq value exceeded the set 35 threshold (Cq=35.48).

*MecA* gene was detected in only one *Staphylococcus aureus* isolate, ID 009 (Cq=31.41). The rest of the Gram-positive *Staphylococcus* isolates were recorded above the threshold value (Cq=35.04 and Cq= 35.66) and were considered negative; the *mecA* gene was not detected in isolate 53. All results are shown in Table 9 and Table 10.

**Table 9:** Resistance genes detected by real-time PCR, by bacterial species.

| **Species** | **Isolates tested, n (%)** | ***blaTEM*<br>n (%)** | ***blaCTX-M-15*<br>n (%)** | ***tetA*<br>n (%)** | ***mecA*<br>n (%)** | **Mean genes per isolate** |
|---|---|---|---|---|---|---|
| *Escherichia coli* | 7 (38.9%) | 7/7 (100.0%) | 6/7 (85.7%) | 6/7 (85.7%) | NT | 2.71 |
| *Staphylococcus aureus* | 5 (27.8%) | 5/5 (100.0%) | 5/5 (100.0%) | 5/5 (100.0%) | 1/4 (25.0%) | 3.20 |
| *Klebsiella pneumoniae* | 2 (11.1%) | 2/2 (100.0%) | 2/2 (100.0%) | 2/2 (100.0%) | NT | 3.00 |
| *Enterobacter agglomerans* | 2 (11.1%) | 2/2 (100.0%) | 2/2 (100.0%) | 2/2 (100.0%) | NT | 3.00 |
| *Klebsiella oxytoca* | 1 (5.6%) | 1/1 (100.0%) | 1/1 (100.0%) | 1/1 (100.0%) | NT | 3.00 |
| *Proteus vulgaris* | 1 (5.6%) | 1/1 (100.0%) | 1/1 (100.0%) | 1/1 (100.0%) | NT | 3.00 |
| **All qPCR isolates** | **18 (100.0%)** | **18/18 (100.0%)** | **17/18 (94.4%)** | **17/18 (94.4%)** | **1/4 (25.0%)** | **2.94** |

Counts are for the 18 isolates selected for qPCR, not for all 57 culture-positive isolates. Positive: Cq ≤ 35. mecA was tested only in *S. aureus* (4 of 5 isolates; isolate 009 positive). NT, not tested. Mean genes per isolate = total gene detections/isolates tested (*E. coli* 19/7, *S. aureus* 16/5, *K. pneumoniae* 6/2, *E. agglomerans* 6/2, *K. oxytoca* 3/1, *P. vulgaris* 3/1; overall 53/18).

**Table 10:** Prevalence of antimicrobial resistance genes for each bacterial species detected using qPCR.

| **Isolate ID** | ***Organism*** | **blaTEM (Cq)** | **blaCTX-M-15 Cq)** | **tetA (Cq)** | **mecA (Cq)** | **Genes Detected(n)** |
|---|---|---|---|---|---|---|
| 077 | *Enterobacter agglomerans* | + (26.66) | + (15.41) | + (16.68) | NT | 3 |
| 087 | *Enterobacter agglomerans* | + (14.88) | + (25.78) | + (27.68) | NT | 3 |
| 011 | *Escherichia coli* | + (24.82) | + (31.15) | + (32.08) | NT | 3 |
| 154 | *Escherichia coli* | + (30.21) | – (37.50) | + (31.93) | NT | 2 |
| 157 | *Escherichia coli* | + (28.32) | + (33.38) | + (28.62) | NT | 3 |
| 181 | *Escherichia coli* | + (32.14) | + (34.02) | – (35.48) | NT | 2 |
| 202 | *Escherichia coli* | + (27.37) | + (19.60) | + (24.71) | NT | 3 |
| 240 | *Escherichia coli* | + (23.29) | + (19.57) | + (24.73) | NT | 3 |
| 252 | *Escherichia coli* | + (18.15) | + (26.40) | + (24.48) | NT | 3 |
| 238 | *Klebsiella oxytoca* | + (11.15) | + (32.96) | + (32.65) | NT | 3 |
| 019 | *Klebsiella pneumoniae* | + (32.17) | + (33.44) | + (33.25) | NT | 3 |
| 029 | *Klebsiella pneumoniae* | + (18.55) | + (31.02) | + (30.28) | NT | 3 |
| 194 | *Proteus vulgaris* | + (23.95) | + (14.74) | + (16.62) | NT | 3 |
| 009 | *Staphylococcus aureus* | + (25.36) | + (28.13) | + (13.60) | + (31.41) | 4 |
| 015 | *Staphylococcus aureus* | + (31.82) | + (33.83) | + (31.68) | – (35.06) | 3 |
| 053 | *Staphylococcus aureus* | + (30.83) | + (30.30) | + (31.30) | ND | 3 |
| 104 | *Staphylococcus aureus* | + (26.07) | + (31.91) | + (31.83) | NT | 3 |
| 112 | *Staphylococcus aureus* | + (24.58) | + (32.24) | + (32.97) | – (35.22) | 3 |
| **Detection rate** |  | **18/18 (100%)** | **17/18 (94.4%)** | **17/18 (94.4%)** | **1/4 (25%)** |  |

NT= Not tested, ND= tested but Not Detected, ‘+’= below Cq threshold of ≤35, ‘-‘= above threshold of ≤35

##### AMR Gene detection per bacterial isolate

The distribution of antimicrobial resistance genes varied among the bacterial species selected for qPCR analysis; *Escherichia coli* accounted for the highest absolute number of ARG detections, followed by *Staphylococcus aureus*. All the tested *K. pneumoniae*, *E. agglomerans, K. oxytoca,* and *P. vulgaris* isolates carried *blaTEM, blaCTX-M-15*, and *tetA* genes. Overall, *blaTEM* was detected in 18/18 (100%) isolates, while *blaCTX-M-15* and *tetA* were each detected in 17/18 (94.4%), as shown in Table 10.

##### Comparison of molecular detection methods

Conventional PCR and real-time PCR produced different detection rates for the targeted antimicrobial resistance genes. Conventional PCR detected *blaCTX-M* in one of 11 selected isolates and did not detect *blaTEM* in any of the isolates tested. qPCR detected *blaCTX-M-15* in 17 of 18 isolates and *blaTEM* in all 18 isolates tested.

Five bacterial isolates were analysed using both methods. The detection rates were summarized separately for each assay because conventional PCR targeted the *blaCTX-M* gene family while qPCR targeted the *blaCTX-M-15* gene, and because the assays differed in their detection methods.

Comparing phenotypic and genotypic resistance showed that the presence of resistance genes did not always align with the observed phenotypic susceptibility. For example, isolate 157, *E. coli*, was phenotypically resistant to only one antimicrobial class (folate inhibitors, SXT), yet resistance determinants blaTEM, blaCTX-M-15, and tetA were detected. In contrast, isolate 181, *E. coli,* was resistant to four antimicrobial classes (fluoroquinolones, cephalosporins, tetracyclines, folate inhibitors), although only blaTEM and blaCTX-M-15 resistance determinants were detected. Isolate 009, *S. aureus*, carried the highest number of resistance genes (n=4), and all selected genes (blaTEM, blaCTX-M-15, tetA, and mecA) were detected. These findings show variation between phenotypic resistance and the selected genetic resistance determinants investigated. See Table 11.

**Table 11:** The combined Antibiotic susceptibility patterns and antimicrobial resistance genes of 18 selected isolates.

| **Genes** | 3 | 3 | 3 | 3 | 3 | 3 | 4 | 3 | 3 | 3 | 2 | 3 | 3 | 3 | 3 | 2 | 3 | 3 |
|---|---|---|---|---|---|---|---|---|---|---|---|---|---|---|---|---|---|---|
| **mecA (Cq)** | NT | – (35.06) | ND | NT | NT | NT | 31.41 | NT | NT | – (35.22) | NT | NT | NT | NT | NT | NT | NT | NT |
| **tetA (Cq)** | 16.6 | 31.7 | 31.3 | 24.7 | 24.7 | 24.5 | 13.6 | 30.3 | 27.7 | 33 | – (35.48) | 16.7 | 32.7 | 32.1 | 33.3 | 31.9 | 31.8 | 28.6 |
| **blaCTX-** | 14.74 | 33.83 | 30.3 | 19.6 | 19.57 | 26.4 | 28.13 | 31.02 | 25.78 | 32.24 | 34.02 | 15.41 | 32.96 | 31.15 | 33.44 | – (37.50) | 31.91 | 33.38 |
| **blaTEM** | 23.95 | 31.82 | 30.83 | 27.37 | 23.29 | 18.15 | 25.36 | 18.55 | 14.88 | 24.58 | 32.14 | 26.66 | 11.15 | 24.82 | 32.17 | 30.21 | 26.07 | 28.32 |
| **MDR (≥3** | **Yes** | **Yes** | **Yes** | **Yes** | **Yes** | **Yes** | **Yes** | **Yes** | **Yes** | **Yes** | **Yes** | **Yes** | **Yes** | No | No | No | No | No |
| **Resistant** | 6 | 5 | 5 | 5 | 5 | 5 | 4 | 4 | 4 | 4 | 4 | 3 | 3 | 2 | 2 | 2 | 1 | 1 |
| **SXT** | **R** | **R** | **R** | **R** | **R** | **R** | **R** | S | **R** | S | **R** | I | **R** | **R** | S | **R** | S | **R** |
| **CEFO-** | I |  |  | **R** | S | S |  | S | S |  | S | S | I | S | S | S |  | S |
| **CEFO** | **R** |  |  | **R** | **R** | S |  |  | S |  | S | I | I | S |  | S |  | S |
| **VANC** |  | **R** | **R** |  |  |  | **R** |  |  | S |  |  |  |  |  |  | S |  |
| **ERY** |  | **R** | **R** |  |  |  | **R** |  |  | **R** |  |  |  |  |  |  | S |  |
| **PEN** |  | **R** | **R** |  |  |  | **R** | S |  | **R** |  |  |  |  | S |  | **R** |  |
| **TET** | **R** | S | I | **R** | **R** | **R** | S | **R** | **R** | I | **R** | S | **R** | I | **R** | S | I | S |
| **CRO** | **R** |  |  | S | **R** | S | N/A | S | S |  | **R** |  | S | I | S | **R** |  | S |
| **CL** | S | **R** | **R** | **R** | S | **R** | S | **R** | **R** | I | S | I | S | I | S | S | S | S |
| **AMP** | **R** |  |  | **R** | **R** | **R** |  | **R** | **R** |  | I | **R** | **R** | S | S | S |  | S |
| **CIP** | **R** | S | S | S | **R** | S | S | S | S | **R** | **R** | **R** | S | S | S | S | S | S |
| **NIT** | S | I | S | I | S | **R** | S | **R** | S | **R** | S | **R** | I | **R** | **R** | S | S | S |
| **SXT (mm)** | 6 | 6 | 6 | 6 | 6 | 6 | 6 | 16 | 6 | 20 | 6 | 19 | 6 | 6 | 19 | 6 | 20 | 6 |
| **CEFO-** | 16 |  |  | 12 | 20 | 30 |  | 26 | 25 |  | 60 | 25 | 20 | 30 | 24 | 26 |  | 40 |
| **CEFO** | 10 |  |  | 10 | 6 | 30 |  | 25 | 24 |  | 30 | 18 | 20 | 30 |  | 24 |  | 30 |
| **VANC** |  | 15 | 13 |  |  |  | 12 |  |  | 18 |  |  |  |  |  |  | 19 |  |
| **ERY (mm)** |  | 10 | 15 |  |  |  | 6 |  |  | 6 |  |  |  |  |  |  | 24 |  |
| **PEN (mm)** |  | 6 | 6 |  |  |  | 6 |  |  | 6 |  |  |  |  |  |  | 22 | 38 |
| **TET (mm)** | 6 | 25 | 20 | 6 |  | 6 | 25 | 6 | 6 | 19 | 6 | 20 | 6 | 20 | 18 | 25 | 20 | 30 |
| **CRO (mm)** | 6 |  |  | 27 | 6 | 28 |  | 27 | 25 |  | 6 |  | 25 | 21 | 26 | 6 |  | 24 |
| **CL (mm)** | 25 | 15 | 15 | 6 | 25 | 12 | 20 | 6 | 6 | 18 | 25 | 18 | 25 | 20 | 21 | 30 | 23 | 30 |
| **AMP (mm)** | 6 |  |  | 6 | 6 | 6 |  | 6 | 6 |  | 15 | 6 | 6 | 18 | 20 | 25 |  | 24 |
| **CIP (mm)** | 6 | 25 | 25 | 20 | 6 | 25 | 24 | 26 | 26 | 6 | 6 | 6 | 24 | 27 | 24 | 38 | 25 | 38 |
| **NIT (mm)** | 20 | 15 | 18 | 15 | 20 | 15 | 18 | 6 | 22 | 6 | 20 | 6 | 12 | 13 | 6 | 24 | 24 | 20 |
| **Isolate** | *Proteus* | *Staphyloco* | *Staphyloco* | *Escherichia* | *Escherichia* | *Escherichia* | *Staphyloco* | *Klebsiella* | *Enterobact* | *Staphyloco* | *Escherichia* | *Enterobact* | *Klebsiella* | *Escherichia* | *Klebsiella* | *Escherichia* | *Staphyloco* | *Escherichia* |
| **Study No.** | 194 | 15 | 53 | 202 | 240 | 252 | 9 | 29 | 87 | 112 | 181 | 77 | 238 | 11 | 19 | 154 | 104 | 157 |

## 4. Discussion

### 4.1 Prevalence of Significant Bacterial Growth in Urine

#### 4.1.1 Prevalence of Significant Bacterial Growth in Urine

The prevalence of significant bacterial growth in urine among healthy young females was found to be 17.5%, this indicates that a substantial proportion of participants had bacterial growth meeting the study’s operational culture threshold despite the absence of urinary tract infection symptoms. This high prevalence may be accounted for by several environmental and behavioral factors commonly reported in low-resource university settings, including inappropriate and frequent use of unprescribed antibiotics, which may disrupt the vaginal and periurethral microbiota and select for antimicrobial-resistant organisms capable of persisting in the urinary tract [50]. Crowded hostel accommodation, shared sanitation facilities, and suboptimal hygiene practices may also increase exposure to enteric organisms and facilitate periurethral colonization [51], thereby increasing the likelihood of urinary tract colonization, although environmental conditions and their direct contribution to culture positivity were not directly evaluated in our study. Additionally, Limited access to routine urinary health screening may also allow bacteriuria to remain undetected and persist within the community with high prevalence, because of the absence of urinary symptoms, especially in resource-limited settings where urinary health screening is not routinely performed [52]. The study was cross-sectional in design, collecting only one urine specimen per participant and using a threshold of ≥10⁴ CFU/mL; thus, it did not confirm whether the observed bacterial growth represented persistent colonization or transient bacteriuria, and was not conclusive for clinically confirmed asymptomatic bacteriuria (ASB). [52].

The prevalence of culture-positive specimens in apparently healthy young females in this study is higher than the 1-5% prevalence of confirmed ASB reported among healthy premenopausal women in the Infectious Diseases Society of America guideline [52]. However, similar high prevalence estimates have been reported in other sub-Saharan African settings; for example, a prevalence of 13.5% was reported among female university students in Ethiopia [53] and 7.0% was reported among non-pregnant women of reproductive age attending a primary healthcare facility in Ghana. [54] In Uganda, Mwaka et al. [55] reported significant bacteriuria in 10% of adult women attending Mulago Hospital, of whom 72.5% were asymptomatic. The differences in prevalence may be due to differences in participant characteristics, recruitment settings, urine culture thresholds, and diagnostic definitions.

With the knowledge we have that healthy female youth with ASB have an increased risk of developing symptomatic UTIs, but without adverse long-term outcomes [52], this high prevalence of bacterial isolates from apparently healthy female students is rather significant, as it gives us evidence of urinary bacterial carriage within a population that is less frequently investigated than symptomatic patients, especially in low-income settings like Uganda, where inappropriate antibiotic use is prevalent. [20, 21] When considered alongside the antimicrobial resistance patterns observed in the identified isolates, these findings highlight the value of community-based surveillance for characterizing bacterial carriage and antimicrobial resistance beyond conventional clinical settings. However, they do not establish a need for routine screening or antibiotic treatment of asymptomatic, non-pregnant women.

#### 4.1.2 Factors associated with significant bacterial growth in urine in apparently healthy females

Significant associations were found between urine culture positivity and urination frequency (p = 0.001), previous urinary tract infection (UTI) episodes within the preceding 12 months (p = 0.026), previous antibiotic use (p = 0.001), and prescription-based antibiotic use (p = 0.002). These findings suggest that urinary habits, previous UTI history, and antibiotic exposure may be relevant to bacterial recovery. However, this study was a cross-sectional design; we did not establish temporal or causal relationships between these factors and culture positivity.

Urination frequency was significantly associated with positive urine cultures, as infrequent voiding of urine may contribute to urinary bacterial persistence by reducing the frequency of mechanical flushing of microorganisms from the urinary tract. Regular urination is a physiological mechanism by which the urinary tract limits bacterial accumulation and colonization. [56]

Recurrent urinary tract infections increase the likelihood of subsequent bacterial colonization; previous UTIs have also been identified as an important predictor that urinary infection may occur again, particularly among women, because bacterial persistence and other host susceptibility factors may contribute to recurrent episodes. Our findings support this established relationship [57, 58].

Furthermore, inappropriate antibiotic use and self-medication are recognized drivers of antimicrobial resistance and persistent colonization; antibiotic exposure may alter the composition of bacterial communities and exert selective pressure favouring organisms with resistance determinants. [51, 52]. Similar patterns of widespread antibiotic self-medication have been reported among university students in Uganda and other African countries [59, 60, 61, 62, 63]; our study findings contribute additional community-based evidence linking these practices with bacterial positivity. Overall, the findings suggest that reported urinary habits, previous UTI episodes, and antibiotic exposure need further investigation as determinants of significant urinary bacterial carriage among apparently healthy female university students. Longitudinal studies investigating more detailed exposure would help characterize these relationships.

#### 4.1.3 Distribution of bacterial isolates

Nine bacterial species were identified among the 57 culture-positive urine specimens; Gram-negative organisms were highest, accounting for 73.7% (42/57) of the isolates. *Escherichia coli* was the predominant species (29.8%), followed by *Staphylococcus aureus* (26.3%) and *Klebsiella pneumoniae* (21.1%).

The predominance of Gram-negative bacteria is consistent with knowledge that, in urinary tract colonization and infection, members of the Enterobacterales can descend from the intestinal microbiota and gain access to the urinary tract through periurethral colonization. [51] The short anatomical proximity of the female urethra to the perineal regions facilitates this route of bacterial entry.

The predominance of *E. coli* is consistent with previous studies that identified *E. coli* as the leading bacterial species recovered from urine in both community and clinical settings. *E. coli* also has a known ability to colonize the urinary tract using virulence determinants (including adhesins, fimbriae, siderophore systems, and biofilm-associated mechanisms) that promote bacterial attachment and persistence. [51, 64]. Nevertheless, these virulence factors were not investigated in the present study, and the recovered *E. coli* isolates were not classified as uropathogenic strains. Although *E. coli* was the most frequently recovered species, it accounted for a smaller proportion of isolates than is commonly reported in studies of symptomatic urinary tract infections, and this difference may reflect variations in study populations, particularly because our study investigation focused on apparently healthy individuals.

In addition to *E. coli*, *Staphylococcus aureus* was recovered from 26.3% (15/57) of culture-positive specimens. *S. aureus* is less frequently identified as a predominant urinary pathogen than *E. coli*. Its relatively high prevalence in the study is eye-catching because *S. aureus* may colonize the skin and perineal region, potentially contributing to contamination during specimen collection, or its recovery may represent transient or persistent bacteriuria. [65, 66] Because there were no repeat urine cultures, these possibilities were not exhaustive. Similar observations have been reported among female university students in Nigeria, where *S. aureus* constituted approximately 20.7% of urinary isolates among asymptomatic bacteriuria cases [67] and 20.3% reported among apparently healthy undergraduate students in southern Nigeria by Akinjogunla and Divine-Anthony [68]. These findings suggest that although *S. aureus* is less frequently isolated than *E*. *coli*, it remains an occasional but recognized urinary isolate in healthy community populations.

Other organisms, including *Klebsiella pneumoniae*, *Enterobacter agglomerans*, *Klebsiella oxytoca*, *Proteus mirabilis*, *Pseudomonas aeruginosa*, and *Citrobacter freundii*, were recovered less frequently. The least isolated organism was *Proteus vulgaris*, accounting for 1.8%. Proteus species are more commonly associated with complicated urinary tract infections, catheterization, and structural abnormalities than with asymptomatic bacteriuria in healthy individuals, which is consistent with the very low numbers in our study findings. This is because the study population was a healthy, community-based group [51, 69], as these conditions are not very frequent. Overall, the bacterial distribution showed that urinary bacterial carriage was not restricted to a single species and included organisms with recognized clinical relevance.

### 4.2 Antibiotic resistance patterns of bacterial isolates from urine of healthy females

#### 4.2.1 Antimicrobial resistance patterns by antibiotic class

The bacterial isolates showed resistance to several antimicrobial classes; the highest reported resistance was against folate inhibitors, trimethoprim-sulfamethoxazole (50.9%), followed by penicillins and tetracyclines (36.8%). These findings call for attention because the antimicrobial panel assessed included agents commonly used to manage bacterial infections. Similar resistance patterns have been reported among urinary isolates in Uganda and from other sub-Saharan African settings, suggesting that resistance to frequently used antibiotics remains an important public health concern [35, 38, 55].

Resistance to folate inhibitors, such as trimethoprim-sulfamethoxazole, may be associated with antimicrobial selection pressure arising from its widespread use for empirical treatment of urinary tract infections and as a prophylaxis against opportunistic infections. This finding agrees with numerous studies from sub-Saharan Africa, the high resistance observed indicates reduced susceptibility to trimethoprim-sulfamethoxazole among the bacterial isolates recovered from these apparently healthy participants and may have implications for treatment should these organisms subsequently cause symptomatic infection. [70].

Similarly, substantial resistance was observed against β-lactam antibiotics, particularly against penicillins and the third-generation cephalosporins (ceftriaxone and cefotaxime). This pattern may involve the widespread production of β-lactamases, which hydrolyze the β-lactam ring and render these antibiotics ineffective. Resistance to these β-lactam antibiotic classes has been associated with increased selection of multidrug-resistant organisms following prior antibiotic exposure, particularly in low-income settings where the consumption of antibiotics is not optimally regulated. [50, 71].

A high level of resistance to tetracyclines was also observed, and this is in agreement with the molecular detection of the tetA gene in 94.4% of selected isolates tested for resistance determinants The tetA gene encodes an efflux pump that actively exports tetracycline from bacterial cells, thereby reducing intracellular drug concentrations. Although tetracyclines are less frequently prescribed for urinary tract infections, resistance genes persist because they are commonly located on transferable plasmids alongside other antimicrobial resistance determinants. So, co-selection by exposure to unrelated antibiotics can maintain tetracycline resistance within bacterial populations [72]. The high prevalence among isolates recovered from apparently healthy female students suggests that tetracycline resistance genes may be widely disseminated within the community, given that tetracyclines are among the most frequently prescribed antibiotics in the world [73]. It also reflects continued selective pressure from tetracycline use within the apparently healthy community, where non-prescription access to antibiotics remains common [72, 74], and continued circulation of tetracycline resistance determinants among apparently healthy individuals.

Resistance to fluoroquinolones was lower than resistance to β-lactam antibiotics, suggesting that these agents remain relatively effective against community-associated urinary isolates in this population. However, the presence of resistant isolates in the apparently healthy population is a concern; these agents are commonly used for the empirical treatment of urinary tract infections. Continued surveillance is therefore necessary to preserve the effectiveness of this important antibiotic class.

Some resistance against nitrofurantoin was observed in some isolates, indicating that although the nitrofurans still retains activity against the majority of urinary isolates but resistance is emerging within community-associated bacteria. Nitrofurantoin has traditionally remained effective against uropathogens because its multiple intracellular targets reduce the likelihood of resistance arising [29]. However, increasing nitrofurantoin resistance has recently been reported in several settings [29, 75]. The resistance observed in our study, therefore, suggests that nitrofurantoin susceptibility should continue to be monitored despite its continued recommendation as a first-line agent for uncomplicated urinary tract infections. The study’s resistance trends are consistent with findings from regional trends regarding bacteriuria and UTIs [76] and other Ugandan studies that reported high levels of resistance among urinary isolates. [35, 38, 55, 77].

#### 4.2.2 Antimicrobial resistance patterns by species

Antimicrobial resistance varied among the bacterial species identified, but the clinical relevance of individual antibiotics depends on organism-specific interpretive criteria. *Escherichia coli*, the predominant isolate, showed substantial resistance to folate inhibitors; trimethoprim-sulfamethoxazole (64.7%), tetracyclines (47.1%), and cephalosporins (35.3%). These findings are consistent with reports in Uganda and other East African settings that report resistance to commonly used antibiotics among urinary *E. coli* isolates. The observed resistance may reflect antimicrobial selection pressure and the capacity of *E. coli* to acquire resistance determinants, including β-lactamase-encoding genes. [35, 38, 55, 77] However, the study did not establish the specific mechanisms responsible for resistance in individual isolates.

*Staphylococcus aureus* showed high resistance to penicillins (80.0%), macrolides (erythromycin, 60.0%), and folate inhibitors; SXT (53.3%). Penicillin resistance in *S. aureus* is commonly associated with β-lactamase production, but for macrolide resistance, it involves target-site modification or antibiotic efflux mechanisms. [78, 79] These findings highlight the importance of antimicrobial resistance surveillance among *S. aureus* isolates recovered from apparently healthy individuals. Although four isolates showed reduced susceptibility during the vancomycin disk-diffusion assessment, the minimum inhibitory concentration method was not carried out to establish conclusive vancomycin resistance, resistance was recorded preliminary.

Among *Klebsiella pneumoniae* isolates, resistance was most frequently observed against tetracyclines (41.7%), followed by nitrofurans and folate inhibitors; trimethoprim-sulfamethoxazole (33.3%) each. *K. pneumoniae* is clinically important because it can acquire antimicrobial resistance determinants, particularly those associated with β-lactam resistance [80]. Our observed resistance patterns suggest that potentially resistant organisms may be recovered from urine even in the absence of urinary symptoms. Other bacterial species demonstrated variable resistance patterns. However, the small numbers of *Pseudomonas aeruginosa*, *Proteus* species, and other less frequently isolated organisms limited comparing their resistance profiles, but yet still, these resistance similarities may reflect sustained antimicrobial selection pressure associated with widespread availability and use of these agents, although differences between studies should be interpreted in context of study populations and geographical settings.

#### 4.2.3 Multidrug Resistance

Multidrug resistance (MDR) was detected in 42.1% (24/57) of bacterial isolates. This finding shows that antimicrobial-resistant bacteria may be carried by individuals even without clinical symptoms, extending the importance of resistance surveillance beyond healthcare settings. The MDR prevalence observed in this study is lower than the 50.9% reported among urinary isolates from symptomatic patients in East Africa [76], which is expected given that clinical infections are more likely to be associated with resistant organisms. However, the finding that 42.1% of isolates from apparently healthy female individuals were MDR indicates that antimicrobial resistance is not confined to clinical settings but is also present within apparently healthy populations, highlighting the under looked patterns of antimicrobial resistance in community settings.

The distribution of MDR varied among bacterial species. *Staphylococcus aureus* accounted for eight MDR isolates (8/15, 53.3%), followed by *Escherichia coli* (6/17, 35.3%) and *Klebsiella pneumoniae* (4/12, 33.3%). Although all *Pseudomonas aeruginosa* (2/2) and *Proteus vulgaris* (1/1) isolates were classified as MDR, these proportions are based on very small numbers and should not be interpreted as exhaustive species-level prevalence estimates. Also, intrinsic resistance must be excluded when determining acquired MDR, particularly for organisms such as *P. aeruginosa*. Enterobacteriaceae members, including *Escherichia coli* and *Klebsiella pneumoniae*, that were substantially MDR are known to harbor plasmids encoding extended-spectrum β-lactamases (ESBLs), which rapidly spread resistance to third-generation cephalosporins as well as other antibiotics. [51, 80] The presence of MDR across multiple unrelated bacterial species indicates broad distribution of antimicrobial resistance within the urinary bacterial isolates of this female study population rather than being confined to a single pathogen. This pattern is consistent with reports of increasing antimicrobial resistance among urinary isolates in sub-Saharan Africa [77]. Our findings continue to show that apparently healthy individuals may serve as reservoirs for multidrug-resistant organisms, allowing resistant strains to persist without clinical detection, which is epidemiologically important as it reflects potential transmission within the community and propagates the dissemination of resistant bacteria in both healthcare and non-healthcare settings.

A significant association was observed between age group and multidrug resistance (p = 0.026), indicating that the distribution of MDR varied across the age groups in the study population. Although the age range of participants was relatively narrow, most MDR isolates were recovered from participants aged 21-23 years, who also constituted the largest proportion of culture-positive participants. This age group represents the majority of undergraduate students and may have high exposure to community-acquired resistant bacteria through shared living environments, increased healthcare interactions, or previous antibiotic use, though these factors were not directly assessed in relation to age in the present study. Previous studies have reported similar associations, although the strength of the relationship varies across populations [58, 59]. The finding, nonetheless, suggests that age-related differences in antimicrobial resistance among healthy young people need further investigation in larger studies. Overall, the reported MDR patterns suggest that bacteria with resistance to several antimicrobial classes may occur among apparently healthy university students and the findings therefore support further investigation of antimicrobial resistance in community populations.

### 4.3 *blaTEM*, *blaCTX-M-15, tet(A) and mecA* Resistance Gene Detection in bacterial isolates

Molecular analysis detected the selected antimicrobial resistance genes among bacterial isolates. Conventional PCR detected *blaCTX-M* in 1 of 11 isolates and mecA in 2 selected staphylococcal isolates, but blaTEM in none. In contrast, qPCR detected *blaTEM* in all 18 tested isolates (100%), while *blaCTX-M-15* and *tetA* were each detected in 17/18 isolates (94.4%). These findings indicate the presence of resistance-associated genetic determinants among the selected isolates, but their detection frequencies were not generalized to all 57 bacterial isolates because molecular testing was performed on a purposively selected subset.

The observed differences between conventional PCR and qPCR may reflect variations in primer design, target specificity, amplification conditions, DNA quality and degradation, and analytical sensitivity [81] rather than conclusive absence of the genes in isolates that were negative by conventional PCR. Conventional PCR relies on end-point visualization of amplified products, while qPCR monitors amplification fluorescence in real time and can offer increased analytical sensitivity. [82] Also, conventional PCR targeted the broader *blaCTX-M* gene family, while qPCR detected *blaCTX-M-15*; these differences limited direct comparisons between the assays.

The detection of *blaTEM* and *blaCTX-M-15* was important because these genes encode β-lactamases associated with resistance to β-lactam antibiotics. Similarly, *tetA* encodes tetracycline resistance through an efflux-pump-associated mechanism. The observed co-detection among selected genes suggests possible coexistence of resistance determinants in an isolate. Also, we observed differences between the molecular findings and phenotypic susceptibility profiles of individual isolates, which implies that the presence of resistance genes does not necessarily establish their expression or confirm phenotypic resistance.

The 100% detection of blaTEM was higher than the 47% reported among ESBL gene-positive clinical isolates at Mbarara Regional Referral Hospital. [83] This difference may partly reflect a small molecular sample in our study, in addition to differences in bacterial species and antimicrobial exposure between study populations.

The 94.4% detection of *blaCTX-M-15* was higher than the 66.32% reported among multidrug-resistant extra-intestinal pathogenic *E. coli* from tertiary healthcare settings in Uganda. [84] Moses et al. [83] also reported *blaCTX-M* in 70% of ESBL gene-positive Gram-negative isolates at Mbarara Regional Referral Hospital, although that study investigated the broader *blaCTX-M* group rather than specifically *blaCTX-M-15*. More similar findings of CTX-M-type ESBL genes have been reported among uropathogens in several African countries, including Burkina Faso [85, 86]. CTX-M enzymes hydrolyze third-generation cephalosporins, particularly cefotaxime and ceftriaxone, thereby reducing the effectiveness of these commonly prescribed antibiotics. Furthermore, CTX-Ms are the most prevalent β-lactamases in community-associated isolates and are typically encoded on transferable plasmids that frequently carry other additional resistance determinants; thus, their presence may contribute to the multidrug-resistant phenotypes observed among several bacterial isolates [51]. Additionally, ESBL-carrying plasmids have the ability to disseminate to other bacteria in the host through conjugation, enabling them to maintain their high presence in the population. [87] important to note is that, in healthy individuals, innate immune defenses and urinary microbiome interactions may limit bacterial infection and tissue damage despite the presence of organisms carrying clinically important resistance genes [88], so apparently healthy individuals may unknowingly serve as community reservoirs of ESBL-producing bacteria capable of disseminating resistance genes, even in the absence of active urinary tract infection. Our study findings underscore the importance of molecular surveillance of antimicrobial resistance genes [89] in apparently healthy populations, as clinically silent carriage may contribute to the community spread of resistant organisms.

The detection of the *tetA* gene corresponded with the phenotypic resistance observed to tetracycline. As earlier mentioned, the *tetA* gene encodes an efflux pump that actively exports tetracycline molecules from the bacterial cell. The persistence of *tetA* may reflect continued selective pressure from tetracycline use within the community, given that tetracyclines are among the most frequently prescribed antibiotics in the world [73] The prevalence of tetA was higher than the 46.32% reported among multidrug-resistant extraintestinal pathogenic *E. coli* in Uganda by Byarugaba et al. [84] but is consistent with studies identifying it as one of the predominant tetracycline resistance genes among urinary Enterobacterales and other uropathogens [51, 90] This difference may reflect small molecular sample in our study, in addition to differences in bacterial species and antimicrobial exposure between study populations.

The *mecA* gene was detected in one of four *S. aureus* isolates investigated by qPCR (25%), indicating the presence of a genetic determinant associated with methicillin resistance; this is important given the substantial resistance to penicillin that was observed among *S. aureus* isolates, even though penicillin resistance alone does not establish methicillin resistance across all recovered *S. aureus* isolates.

Overall, the molecular findings provide preliminary evidence of the presence of the selected antimicrobial resistance determinants among urinary bacterial isolates from apparently healthy female students. However, the limited molecular sample restricts exhaustive, conclusive interpretation of gene prevalence and genotype-phenotype relationships.

## 5. Conclusions and recommendations

### 5.1 Conclusions

This study identified significant bacterial growth in 17.5% of urine specimens collected from apparently healthy female undergraduate students at Mbarara University of Science and Technology, with *Escherichia coli*, *Staphylococcus aureus*, and *Klebsiella pneumoniae* being the predominant isolates. Resistance to commonly used antibiotics, particularly folate pathway inhibitors; trimethoprim-sulfamethoxazole, penicillins, and tetracyclines, was observed, alongside a substantial proportion of isolates initially classified as multidrug-resistant. Molecular analysis detected selected resistance determinants, including *blaTEM*, *blaCTX-M-15*, *tetA*, and *mecA*, although findings were limited to a purposively selected subset of isolates. Overall, the study highlights the occurrence of antimicrobial-resistant bacteria among apparently healthy university students and shows the importance of community-based AMR and antimicrobial resistance gene surveillance, responsible antibiotic use, and further investigations using validated susceptibility and molecular methods.

### 5.2 Recommendations

#### 5.2.1 Recommendations from the study

Based on the observed AMR patterns and the association between non-prescription antibiotic use and positive bacterial culture, MUST should strengthen antimicrobial stewardship and antibiotic-awareness initiatives among students, particularly emphasizing appropriate antibiotic use, avoidance of non-prescription antibiotic use, and seeking professional healthcare advice before using antibiotics.

Periodic surveillance of asymptomatic bacteriuria and antimicrobial resistance among female students at MUST may be considered to monitor changes in bacterial and antimicrobial resistance patterns over time. Such surveillance would provide evidence to guide future university-level health interventions.

Health education for female students at MUST should reinforce appropriate healthcare-seeking behaviour and awareness of urinary health and responsible antibiotic use. These interventions should be incorporated into existing student health-promotion activities where feasible.

#### 5.2.2 Recommendations for Future Research

Future studies should include larger and more diverse study populations from multiple universities and other population groups to determine whether the findings observed among female undergraduate students at MUST are also present in other populations.

Longitudinal studies are recommended to assess changes in bacterial carriage and antimicrobial resistance patterns over time and to better investigate temporal relationships between antibiotic use and antimicrobial resistance.

Further research should investigate behavioral, environmental, and healthcare-related factors associated with bacterial carriage and antimicrobial resistance among university students.

Future molecular studies should include a larger number of bacterial isolates and a broader range of antimicrobial resistance genes and investigate gene expression and other resistance mechanisms. Advanced approaches such as expanded quantitative urine culture (EQUC) and 16S rRNA gene sequencing may also be used to provide more comprehensive characterization of urinary bacterial communities.

## 6. Study limitations

This study provides evidence of urinary bacterial carriage, antimicrobial resistance patterns, and selected resistance genes among apparently healthy female undergraduate students, a population less frequently investigated than symptomatic patients. Our integration of routine bacterial culture, antimicrobial susceptibility testing, and molecular analysis enabled us to characterize both phenotypic and selected genotypic resistance patterns.

Nevertheless, several limitations were encountered. Temporal or causal relationships could not be established because a cross-sectional design was used, while recruitment from a single university limited generalizability to the wider female youth population in Uganda. Although 325 participants were recruited, only 57 bacterial isolates were recovered, resulting in small species-specific samples and limited statistical precision; the ORs are not adjusted for confounding; there is little power to adjust. The study used a prespecified culture-positivity threshold of ≥10⁴ CFU/mL to identify isolates for microbiological characterization, lower than the conventional ≥10⁵ CFU/mL criterion used to define clinically confirmed asymptomatic bacteriuria in women, and because only one urine specimen was collected from each participant, the culture-positive findings should therefore be interpreted as significant urinary bacterial growth for the study rather than clinically defined asymptomatic bacteriuria. Bacterial identification relied on conventional phenotypic methods without molecular confirmation; routine culture may miss out fastidious or low-abundance organisms detectable by more sensitive approaches such as EQUC or 16S rRNA sequencing. Also, vancomycin susceptibility in *S. aureus* was assessed using disk diffusion only; therefore, the reported resistance is preliminary and require confirmation using an appropriate MIC-based method and should be interpreted cautiously.

Molecular analysis was resource-limited and focused on selected isolates, primarily those with phenotypic resistance, and on selected resistance genes (blaTEM, blaCTX-M/blaCTX-M-15, tetA, and mecA). So, gene-detection frequencies cannot be generalized to all isolates or participants, and the molecular findings do not represent all possible resistance mechanisms or gene expression. Discordance between conventional PCR and qPCR may have resulted from differences in primers, amplification conditions, and analytical sensitivity. Also, the absence of a negative/no-template control during conventional PCR limited the ability to exclude possible contamination or non-specific amplification. Analysis of Multidrug resistance was classified using the observed antimicrobial susceptibility profiles without systematically excluding intrinsic resistance and of factors associated with MDR was limited to bivariate Chi-square and Fisher’s exact tests and did not adjust for potential confounding; therefore, the observed associations should be interpreted as crude associations. Despite these limitations, the study provides preliminary data that may inform further community-based antimicrobial resistance gene surveillance in Uganda.

## Data Availability Statement

The data supporting the findings of this study are available for academic and research purposes. The data will be shared in anonymised form, without personally identifying participant information, subject to applicable ethical and institutional requirements. Data can be accessed via zenodo; https://doi.org/10.5281/zenodo.24497919

## Author Contributions

Nakalema Fridaus: Conceptualization, methodology, investigation, data curation, formal analysis, and writing - original draft.

Grace Kagoro, Hilda Ikiriza, and Jeninah Atwebembeire: Supervision, methodology, validation, and writing - review and editing. All three supervisors contributed equally to these roles.

## Acknowledgements

The authors acknowledge the assistance of the fifth-year medical student who supported urine sample collection during the study. We also thank all the students who participated in the study.

## List of acronyms and abbreviations

AMR: Antimicrobial Resistance
AMP: Ampicillin
ARG: Antimicrobial Resistance Gene
ASB: Asymptomatic Bacteriuria
AST: Antimicrobial Susceptibility Testing
*blaCTX-M*: Beta-lactamase CTX-M gene
*blaCTX-M-15*: Beta-lactamase CTX-M-15 gene
*blaTEM*: Beta-lactamase TEM gene
BHI: Brain Heart Infusion
CFU: Colony-Forming Unit
CIP: Ciprofloxacin
CL: Chloramphenicol
CLED: Cystine-Lactose-Electrolyte-Deficient Agar
CLSI: Clinical and Laboratory Standards Institute
Cq: Quantification Cycle
CRO: Ceftriaxone
CTX: Cefotaxime
DNA: Deoxyribonucleic Acid
EQUC: Expanded Quantitative Urine Culture
ERY: Erythromycin
ESBL: Extended-Spectrum Beta-Lactamase
HGT: Horizontal Gene Transfer
MDR: Multidrug Resistance
*mecA*: Methicillin Resistance Gene
MHA: Mueller-Hinton Agar
MIC: Minimum Inhibitory Concentration
MSU: Midstream Urine
MUST: Mbarara University of Science and Technology
MUST-REC: Mbarara University of Science and Technology Research Ethics Committee
NIT: Nitrofurantoin
NTC: No-Template Control
PCR: Polymerase Chain Reaction
PEN: Penicillin
qPCR: Quantitative Polymerase Chain Reaction
SXT: Trimethoprim-Sulfamethoxazole
*tetA*: Tetracycline Resistance Gene
TET: Tetracycline
TSI: Triple Sugar Iron Agar
UPEC: Uropathogenic *Escherichia coli*
UTI: Urinary Tract Infection
VANC: Vancomycin
WHO: World Health Organization

## Supporting information

**SI Fig 1: Plate showing REC Approval letter**

**SI Fig 2: AST Plates; Sample 192 showing complete phenotypic resistance to penicillin, P and erythromycin, E (a) Sample 207 showing complete phenotypic resistance to trimethoprim sulfamethoxazole, SXT (b)**

**SI Fig 3: Biochemical tests; Sample 011 showing a) Simmons citrate negative, b) Indole positive, c) yellow slant/butt and gas release, d) urease negative (A) and Sample 014 showing a) Simmons citrate negative, b) Indole positive, c) yellow slant/butt and gas release, d) urease negative (B)**

**SI Fig 4: Concentration of isolate DNA as per QPCR**

**SI Fig 5: Amplification curve for the blaTEM gene**

**SI Fig 6: Melting peak for the blaTEM gene**

**SI Fig 7: Amplification curve for the bla-CTX-M gene**

**SI Fig 8: Melting peak for the blaCTX-15 gene**

**SI Fig 9: Amplification curve for the mecA gene**

**SI Fig 10: Melting peak for the mecA gene**

**SI Fig 11: Amplification curve for the tetA gene**

**SI Fig 12: Melting peak for the tetA gene**

